# EnviroTag identifies Kupffer cells as architects of microenvironmental immunosuppression in liver metastasis

**DOI:** 10.64898/2026.12.09.772271

**Authors:** Vangelis Bonis, Lars Abgottspon, Nithyapriya Kumar, Florian Mair, Nadezhda Rotankova, Helmuth Gehart

## Abstract

Metastasis remains the main cause of cancer-related death. Dissecting the earliest steps of metastasis has been constrained by technologies incapable of capturing inherently rare and transient tumor-microenvironment interactions. To overcome this limitation, we developed EnviroTag, a highly sensitive, receptor-based niche-labeling system, enabling identification of microenvironments even at the micro-metastatic stage. Using EnviroTag, we reconstructed co-evolution of colorectal cancer (CRC) cells and their microenvironment during liver metastasis from the point of initial cell seeding. Our data revealed a transient tumor-Kupffer cell interaction 12 hours after extravasation as necessary initiation event for a cascade of cellular interactions that ultimately reprogram the microenvironment from an inflammatory to a highly immunosuppressive state. Disruption of tumor–Kupffer cell interactions at this critical timepoint or transiently blocking the resulting IL1β response prevented development of immunosuppressive features and led to clearance of otherwise refractory CRC metastases upon immune checkpoint inhibition. Thus, EnviroTag revealed a Kupffer-cell–dependent checkpoint that irreversibly altered the trajectory of metastatic development and offers new opportunities to reprogram metastatic disease.

---

Metastasis is a highly inefficient process, as only 0.02% of disseminated tumor cells successfully seed host organs and establish secondary lesions.^1^ Despite this inefficiency, metastatic disease accounts for more than 90% of cancer-related deaths.^2^ Among metastatic cancers, colorectal cancer (CRC) poses a major global health challenge due to its high incidence and lack of durable treatment options.^3,4^ For the majority of patients with metastatic disease (>95%), chemotherapy remains the primary treatment option, as immunotherapy has only shown efficacy in the small subset of microsatellite instability-high (MSI-H) tumors.^5–8^ Treatment failure in microsatellite-stable (MSS) CRC is linked to cell-state diversification generating chemotherapy-resistant subpopulations,^9,10^ and the development of highly immunosuppressive microenvironments that limit immunotherapy applicability.^11–13^ A deeper understanding of tumor–microenvironment co-evolution in metastatic CRC is therefore essential.

Much of our knowledge about metastatic environments stems from characterization of fully developed macro-metastases, which fails to capture the earliest tumor–microenvironment interactions that initiate the co-evolution process that eventually leads to overt macroscopic metastasis. Spatial technologies such as Visium, Slide-seq and Stereo-seq and niche-labelling systems such as sLP-mCherry and LIPSTIC have started transforming our understanding of tissue landscapes and cellular communication networks.^14–20^ However, sensitivity of spatial technologies fails to resolve interactions of rare cell populations, while niche labelling tool performance remains constrained by requirements for high transgene expression (sLP-mCherry) or stable receptor–ligand engagement (LIPSTIC). Thus, capturing the full diversity of early and transient microenvironmental interactions around individual cells therefore remains highly challenging.

To overcome these limitations, we developed EnviroTag, a highly sensitive niche-labeling system based on active, receptor-mediated uptake of locally produced fluorophores. In this study, we demonstrated that high labeling and uptake efficiency of EnviroTag enabled robust and cell type-agnostic niche labeling even at single-cell stages of liver colonization by colorectal cancer cells. This sensitivity enabled identification of tumor-niche interactions that would remain undetectable by currently available systems. Combining EnviroTag with single-cell RNA sequencing, we reconstructed the co-evolution of CRC cells and their microenvironment from the moment of hepatic extravasation to the stage of macro-metastasis. We identified a cascade of events initiated by the first specific interaction between CRC cells and Kupffer cells, which sequentially remodeled the TME toward a highly immunosuppressive state characteristic of MSS CRC. Temporary disruption of tumor–Kupffer cell interactions, or transient blockade of IL-1β, completely abrogated TME maturation and sensitized otherwise refractory CRC metastases to immune checkpoint inhibition. Thus, EnviroTag revealed a previously unknown critical Kupffer cell–tumor cell interaction during engraftment as the nucleation point of TME evolution in metastatic CRC and provided a detailed roadmap of tumor–TME co-evolution that underscores the potential of targeting early tumor–niche interactions to reprogram metastasis development.

## EnviroTag: a receptor-mediated niche-labelling system with single-cell sensitivity

EnviroTag leverages the highly specific interaction between diphtheria toxin (DT) and the human HB-EGF receptor (also known as DTR) to achieve efficient, receptor-dependent fluorophore uptake (**Fig.1a**). DT is a single-chain polypeptide composed of three domains: an enzymatically active domain (dtA), a translocation domain (dtT), and a receptor-binding domain (dtR).^21^ The toxin binds DTR via dtR, triggering endocytosis into clathrin-coated vesicles. Subsequently, dtA is released into the cytoplasm via a pH-sensitive pore (dtT) and blocks protein synthesis.^22,23^ Two point mutations (K51E/E148K) completely abolish dtA toxicity,^24^ enabling fusion of an acid-resistant fluorophore to inactive DT (iDT) for cytotoxicity-free fluorophore delivery. To identify the optimal configuration for maximizing labelling efficiency and sensitivity, we cloned three EnviroTag variants into a common vector backbone: EnviroTag-aTR (full-length), EnviroTag-TR (lacking dtA) and EnviroTag-R (lacking both dtA and dtT) (**Fig.1b**), and compared each against a passive-uptake niche-labelling system, sLP-Cherry^18^, in an otherwise identical construct. EnviroTag-R was markedly superior to all other variants, achieving a 45-fold increase in average labelling intensity over passive uptake and near-complete labelling (>97%) of receiver cells exposed to conditioned medium, conditions under which all other constructs, including sLP-Cherry, produced only partial, low-intensity signal (**Extended Data Fig.1a–c, Fig.1d**). Labelling was detectable within 10 minutes, reached maximum intensity by 5 hours, and was strictly dependent on DTR expression in receiver cells, confirming cell-type specificity (**Fig.1e**). To enable unambiguous distinction of sender from receiver cells, we incorporated nuclear EGFP separated from EnviroTag-R by a P2A-hUbi sequence (**Fig.1c**), ensuring rapid co-translational protein separation^25^ (**Extended Data Fig.1d**) and correct subcellular targeting of both fluorophores (**Extended Data Fig.1e**), without any loss of labelling efficiency (**Fig.1f, Extended Data Fig.1f**). The most stringent test of EnviroTag’s sensitivity was whether a small cluster of primary cells, a scenario directly relevant to early micro-metastatic colonization, could reliably label its niche. Transgene expression in primary cells is typically far lower than in cell lines, representing a fundamental bottleneck for existing labelling systems. We introduced EnviroTag into primary colon organoids via transposon delivery, yielding robust, uniform expression without selection for high expressors (**Fig.1f**). When these organoids were seeded at single-cell density onto DTR-expressing primary mouse hepatocytes isolated from *CMV-Cre;R26-DTR* mice, EnviroTag induced clear punctate labelling of hepatocytes within paracrine range, while hepatocytes more than 50 µm away remained completely unlabeled (**Fig.1g–h**). These data demonstrate that EnviroTag achieves reliable, spatially restricted niche labelling from a single primary sender cell, a sensitivity regime that is inaccessible to passive-uptake systems and that directly enables the characterization of micro-metastatic niches at the earliest stages of liver colonization.

**Fig. 1:**
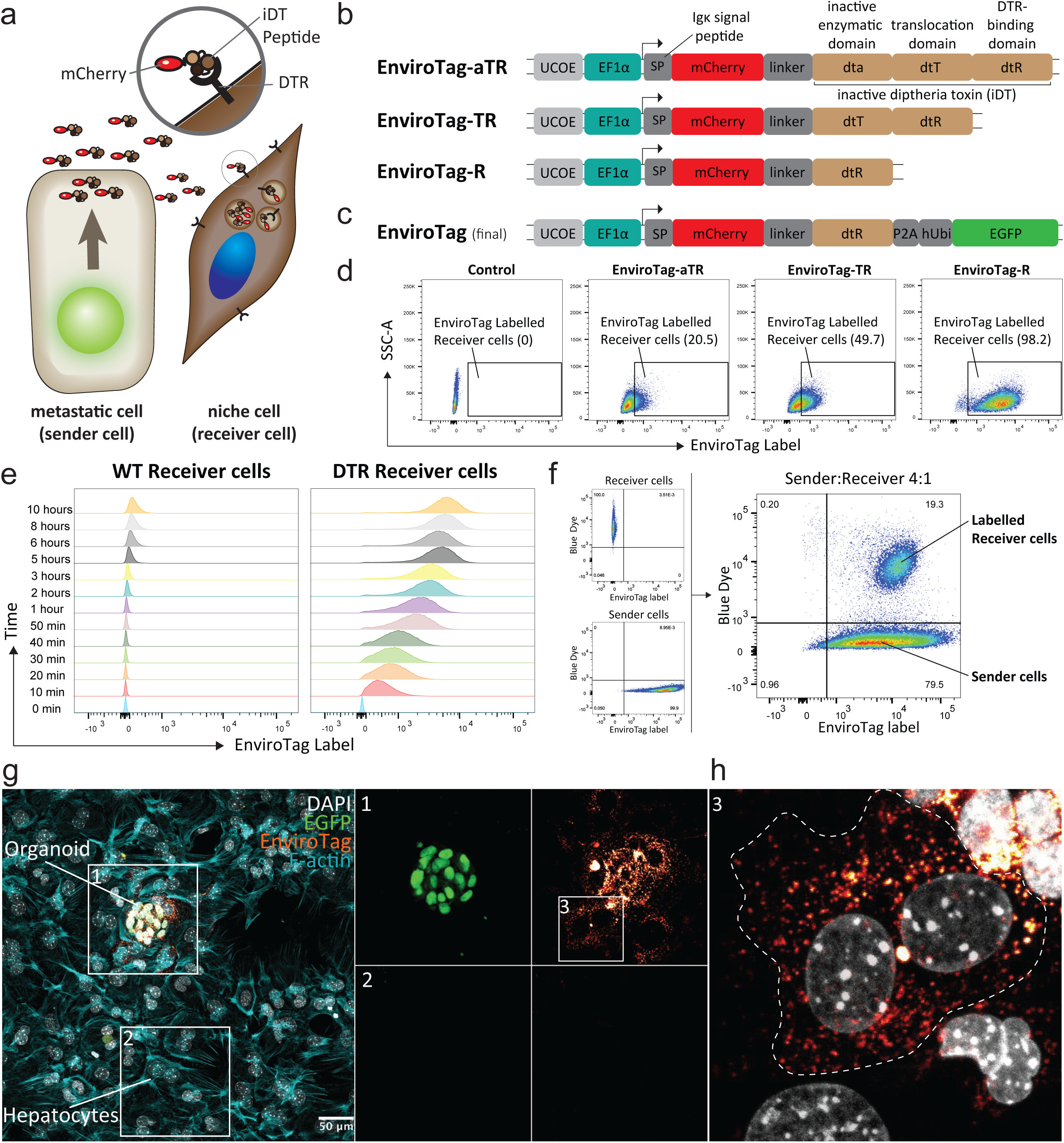
EnviroTag: a receptor-mediated niche-labelling system with single-cell sensitivity. **a**, Schematic depiction of EnviroTag strategy. **b**, Schematic depiction of EnviroTag-aTR, EnviroTag-TR and EnviroTag-R DNA constructs. **c**, Schematic depiction of the final version of EnviroTag DNA construct co-expressing EnviroTag label and EGFP. **d**, Flow cytometry analysis of HEK293Ts expressing DTR, treated with 20% EnviroTag-sender conditioned medium for 24 hours Data are representative of three independent experiments. **e**, Time-course flow cytometry of wild-type (WT) and DTR-expressing HEK293T cells treated with 20% EnviroTag-sender conditioned medium for 10 min to 10 h, showing time-dependent EnviroTag uptake. **f**, Flow cytometry analysis of co-cultures of EnviroTag sender and EnviroTag receiver HEK293T cells mixed at a 4:1 ratio and analyzed after 48 h, demonstrating label transfer from sender to receiver cells. Data are representative of three independent experiments. **g**-**h**, Confocal imaging of EnviroTag labeling in co-cultures of EnviroTag sender mouse organoids and EnviroTag receiver primary hepatocytes (1:1000 ratio). Cells were analyzed 48 h after co-culture. Insets 1 and 2 show EnviroTag labeling of organoid-proximal (1) but not distal (2) hepatocytes. Inset 3 (**h**) highlights successful EnviroTag uptake by organoid-proximal hepatocytes. Dashed lines outline hepatocyte borders.

## High sensitivity of EnviroTag enables proximity-based identification of microenvironment populations even at the micro-metastatic stage

Progressive cell-state diversification and TME remodeling are central drivers of therapy resistance in CRC,^9,11,13,26,27^ yet the earliest tumor-microenvironment interactions initiating these processes have remained inaccessible to existing technologies. We therefore asked whether EnviroTag could identify metastatic CRC cells and their microenvironment from the moment of hepatic extravasation. We engineered EnviroTag-expressing colon organoids to carry *Apc*, *Trp53* and *Smad4* inactivating mutations together with a *Kras^G12D^* activating mutation (**Fig.2a–b, Extended Data Fig.2a**), a profile that allows liver metastasis formation in syngeneic mice.^28–30^ After confirming that CRC EnviroTag organoids maintained high labeling capacity in vitro (**Extended Data Fig.2b**), we transplanted dissociated organoids via the mesenteric vein into DTR-expressing recipient mice (*CMV-Cre;R26-DTR* or *R26-CreERT2;R26-DTR* that enable constitutive or tamoxifen-induced DTR expression in all body cells, respectively), to mimic the physiologic route of liver colonization by CRC (**Fig.2c**).^31^ EnviroTag expression had no detectable effect on metastatic size or frequency, ruling out immune rejection of labelled cells (**Extended Data Fig.2c–d**). Histological analysis shortly after metastatic seeding (12 hours post-transplantation), showed that EnviroTag had already efficiently labelled the immediately surrounding microenvironment of even individual metastatic cells (**Fig.2d**), demonstrating a higher sensitivity level compared to passive-uptake systems that would only label efficiently when expressed by a large amount of sender cells. Labelling was equally effective at micro-metastatic (days 3-5) and macro-metastatic stages (days 10-30) (**Fig.2d, Supplementary Video 1**). To test whether receptor-mediated transfer enables unbiased labelling across various cell types, we profiled labelling efficiency across 11 liver cell populations using a 15-antibody flow cytometry panel (**Extended Data Fig.2e**). EnviroTag achieved robust labelling across all tested populations, notably including cell types that were typically difficult to mark with passive uptake systems such as hepatocytes, fibroblasts, endothelial cells, and B and T cells, enabling clean separation of tumor-proximal from tumor-distant counterparts in each (**Fig.2e–f, Extended Data Fig.2f**). Taken together, these results establish EnviroTag as the first proximity-labelling system capable of capturing the full cellular composition of the metastatic microenvironment from the moment of single-cell arrival in a target organ, providing a foundation for dissecting tumor-microenvironment interactions at previously inaccessible stages of metastatic colonization.

**Fig. 2:**
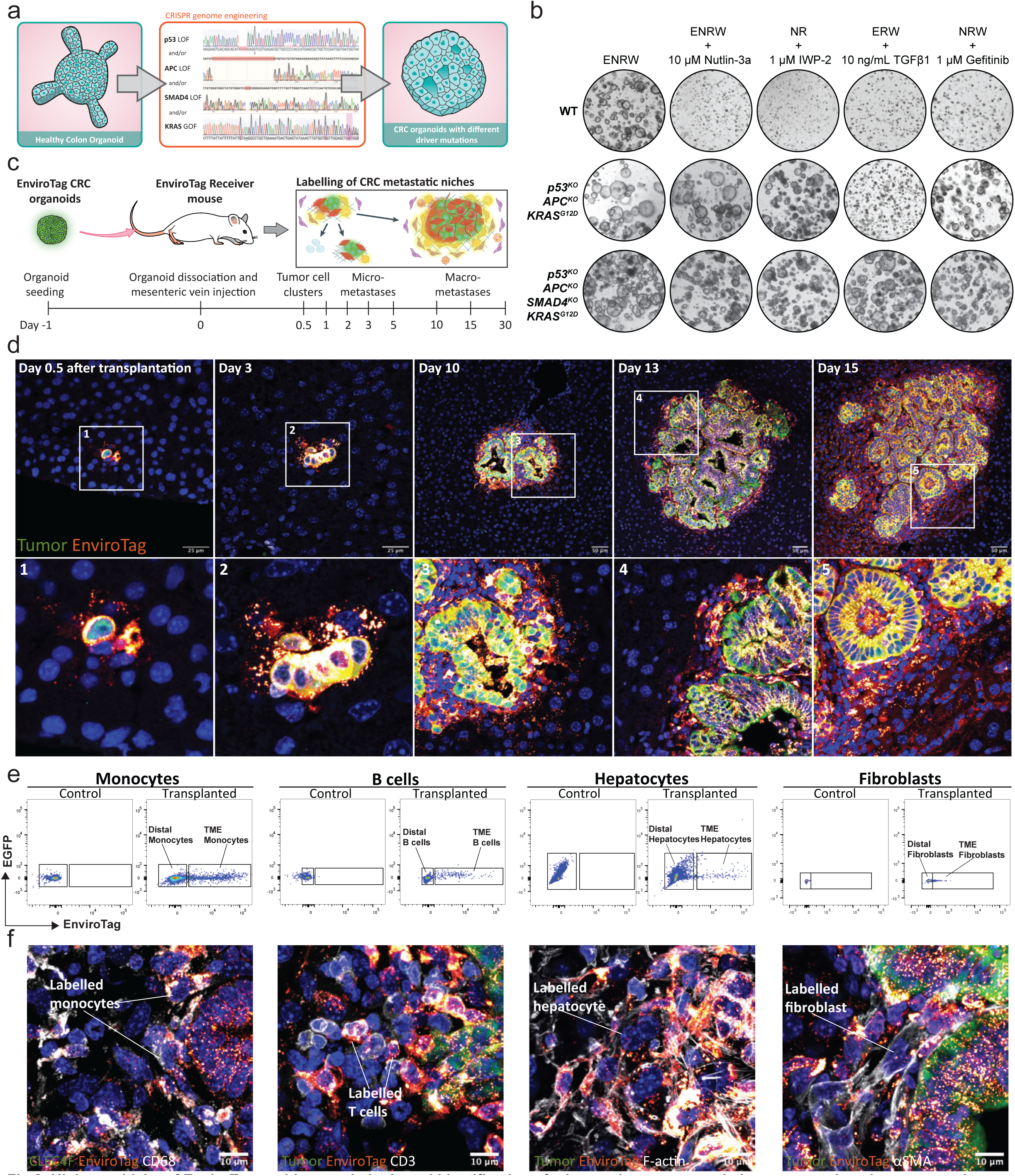
High sensitivity of EnviroTag enables proximity-based identification of microenvironment populations even at the micro-metastatic stage. **a**, CRISPR–Cas9-mediated genetic engineering of healthy mouse colon organoids to introduce CRC driver mutations and generate distinct oncogenic backgrounds. **b**, Representative images of mouse colon organoids cultured in complete medium (ENRW) or selective media lacking specific growth factors to enrich for defined mutant genotypes. **c**, Schematic of the experimental strategy for in vivo microenvironment identification of metastatic CRC. **d**, Confocal microscopy of EnviroTag niche labelling in vivo at 0.5–15 days after EnviroTag-CRC organoid transplantation. Insets 1–5 show EnviroTag labelling of tumor-proximal cells at higher magnification. **e**, Flow cytometry quantifying EnviroTag labelling efficiency across distinct hepatic cell populations in dissociated livers from EnviroTag-CRC-transplanted mice, analyzed 10 days post-transplantation. For gating strategy, see Extended Data Fig. 2e. Data are representative of three independent experiments. **f**, Confocal imaging of liver cryosections from EnviroTag-CRC-transplanted mice, stained with indicated antibodies to visualize EnviroTag-labelled monocyte-derived macrophages (CLEC4F^-^CD68^+^), T cells (CD3^+^), hepatocytes (F-actin) and fibroblasts (αSMA^+^).

## EnviroTag captures dynamic tumor and TME co-evolution during metastatic progression

Having established EnviroTag’s single-cell labelling capacity *in vivo*, we next exploited its dual-fluorophore design to simultaneously capture spatial identity and transcriptional state at single-cell resolution. Tumor cells (EGFP^+^;EnviroTag^+^), tumor-proximal cells (EGFP^−^;EnviroTag^+^) and adjacent normal liver cells (EGFP^−^;EnviroTag^−^) were index-sorted and profiled by VASA-seq^32^ across timepoints spanning 12 hours to 30 days post-transplantation, yielding 5,246 cells from 29 animals (**Fig.3a**). Unsupervised clustering identified 13 major cell populations, including tumor cells, liver-resident non-immune cells (hepatocytes, endothelial cells, fibroblasts), liver-resident immune cells (Kupffer cells) and recruited immune populations (monocyte-derived macrophages, neutrophils) (**Fig.3b-c**). Further subclustering of macrophage, Kupffer cell and dendritic cell populations revealed transcriptionally distinct subsets, several of which have been previously described in human and mouse datasets (**Fig.3b, Extended Data Fig.3a**).^11,33–47^ Importantly, EnviroTag fluorescence enabled precise spatial annotation of each cell as proximal or distal to metastatic lesions (**Fig.3d**). Validation against known TME markers confirmed the accuracy of this annotation: tumor-proximal macrophages showed elevated expression of immunosuppressive molecules *Arg1*, *Spp1* and *Cd274* (PD-L1),^27,48^ and tumor-proximal fibroblasts expressed CAF markers *Postn*, *Acta2* and *Fap* (**Fig.3f**),^49^ consistent with their activation within the CRC microenvironment. A comprehensive overview of transcriptomic differences between proximal and distal populations is provided in **Supplementary Table 1**. Re-clustering of tumor cells revealed distinct molecular profiles, including clusters of regenerative-like cells, clusters associated with interferon responses and clusters associated with hypoxia (**Fig.3e**, **3g-h, Extended Data Fig.3b**). Moreover, we identified cell states characterized by expression of known regenerative markers such as *Emp1* and *Anxa1* (“regenerative stem-like” cluster) as well as ones that predominantly expressed conventional stem cell markers such as *Lgr5* and *Ephb2* (e.g. “Lgr5+ hypoxic”, “Lgr5+ Hexb+” clusters) (**Fig.3g**). Notably, several clusters expressed *Cd274* (PD-L1) and *Spp1*, highlighting tumor-intrinsic immunosuppressive programs that emerged during liver colonization (**Fig.3g**). Together, these data demonstrate that combining EnviroTag with single-cell transcriptomics provides an unbiased, cell-type-agnostic framework for reconstructing the full transcriptional landscape of the CRC metastatic ecosystem.

**Fig. 3:**
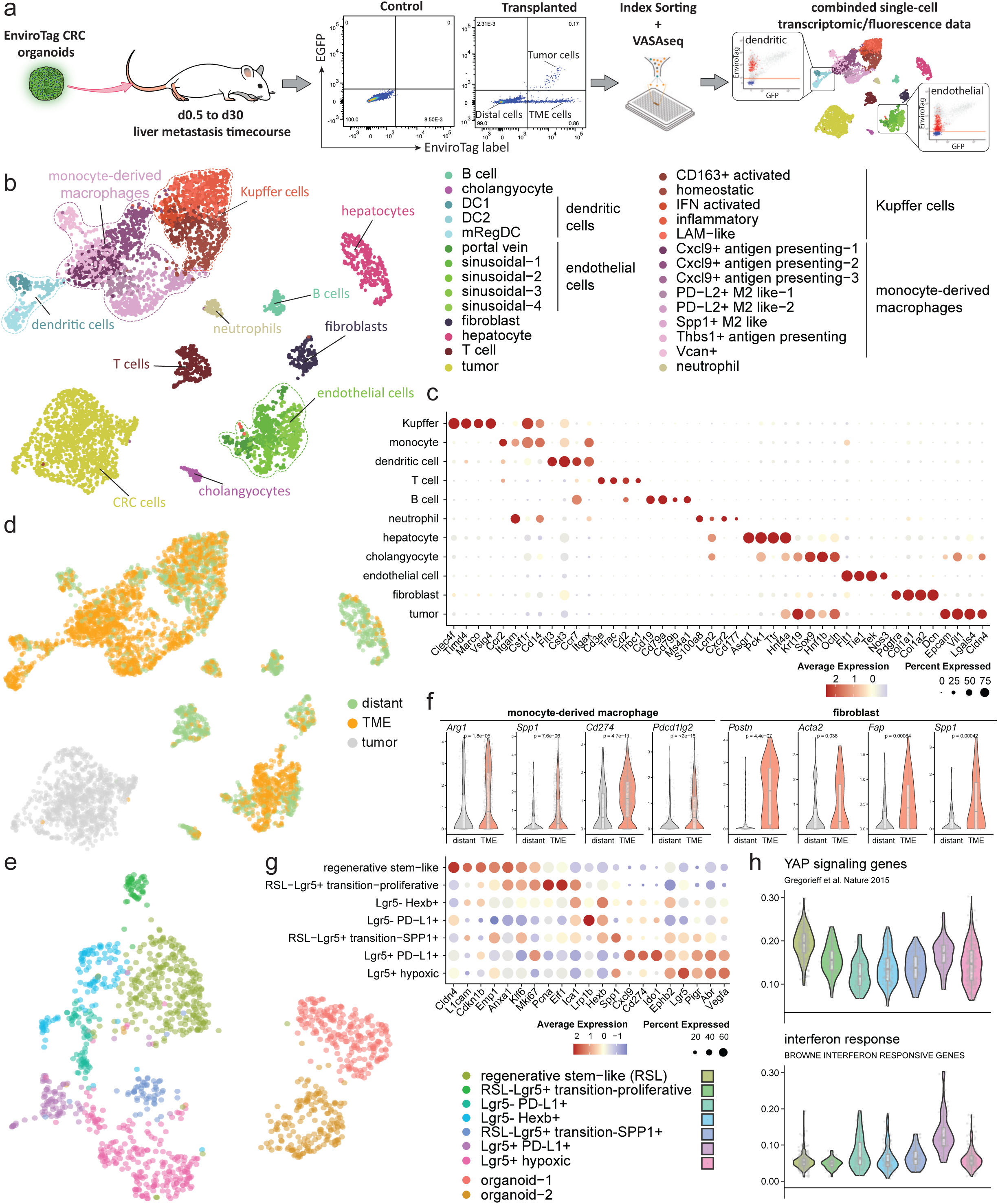
EnviroTag captures dynamic tumor-niche interactions during metastatic progression. **a**, Schematic of the index-sorting strategy combining EnviroTag-based spatial annotation with VASA-seq profiling of tumor cells (EGFP^+^EnviroTag^+^), tumor-proximal niche cells (EGFP^-^EnviroTag^+^) and distant liver cells (EGFP^-^EnviroTag^-^) sorted into 384-well plates. **b**, UMAP of cell populations and subclusters identified by VASA-seq. **c**, Dot plot of canonical marker gene expression across cell populations in **b**. **d**, UMAP showing spatial annotation of tumor, TME and normal liver cells based on EnviroTag fluorescence intensity. **e**, UMAP of reclustered CRC tumor cells. **f**, Violin plots of differentially expressed genes between tumor-proximal and distant fibroblasts and macrophages. **g**, Dot plot of selected marker gene expression across CRC subclusters in **e**. **h**, Violin plots of selected transcriptional signatures across CRC subclusters in **e**.

## A defined cascade of events controls development of liver metastasis

To reconstruct the order of events in tumor-TME co-evolution from the point of metastatic seeding in the liver, we integrated cell frequency, gene expression signatures and ligand–receptor interaction (CellChat2)^50^ analysis across our EnviroTag dataset. Based on major shifts in tumor and TME composition, we identified four sequential metastatic phases: Survival, Engraftment, Expansion and Hypoxia (**Fig.4a-b**).

**Fig. 4:**
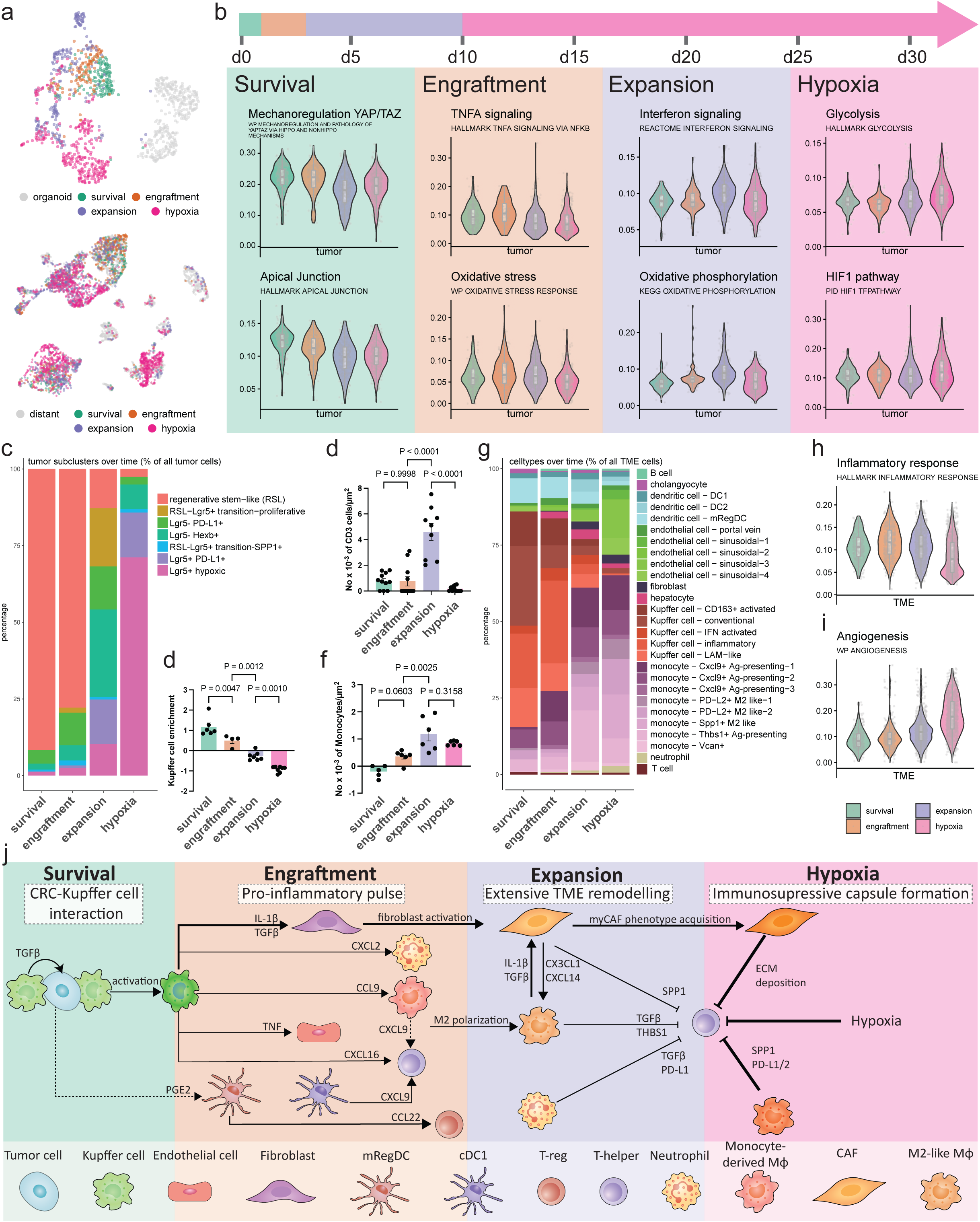
A defined cascade of events controls development of CRC liver metastasis. **a**, UMAPs of tumor (upper) and TME (lower) cells across the four phases of metastatic progression. **b**, Violin plots of selected transcriptional signatures in tumor cells across Survival, Engraftment, Expansion and Hypoxia phases. **c**, Stacked bar chart of tumor cell cluster composition across metastatic phases. **d-f**, Quantification of Kupffer cell (**d**), T cell (**e**) and monocyte-derived macrophage (**f**) enrichment in the TME during metastatic progression. Data represent mean ± s.e.m.; n = 6–8 mice per group; one-way ANOVA. **g**, Stacked bar chart of TME cell composition across metastatic phases. **h-i**, Violin plots of selected transcriptional signatures in TME cells across metastatic phases. **j**, Schematic of the tumor-TME communication network during metastatic progression.

During the Survival phase (12 h), tumor cells downregulated conventional stem cell programs (*Lgr5*, *Ephb2*) and acquired fetal/regenerative phenotypes (*Anxa1*, *Emp1*, *L1cam*) with high YAP and FAK activation signatures (**Fig.3g**, **4b-c, Extended Data Fig.4a**). This was consistent with previously described phenotypic switches that occur when CRC cells travel through the circulatory system.^11,51–54^ This also coincided with high expression of apoptosis (**Extended Data Fig.4a**) and apical junction (**Fig.4b**) related genes most likely indicating high cellular stress as result of recent loss of tissue context. Strikingly, EnviroTag-guided proximity labelling revealed that Kupffer cells dominated the TME at this stage (>70% of TME cells, **Fig.4d, g**). A 2.32-fold (Log_2_FC=1.16) enrichment of Kupffer cells around tumor cells (compared to average Kupffer cell distribution) was confirmed by histology and indicated specific retention of tumor cells upon Kupffer cell contact. This highlighted Kupffer cells as the first cell population to engage arriving tumor cells. While conventional, homeostatic Kupffer cells were the most enriched subset in the tumor microenvironment, we also recorded the starting appearance of subsets expressing elevated levels of inflammation- and ECM-remodeling-associated markers such as *Il1b*, *Tnf* and *Mmp12*, as early as 12 hours of tumor cell arrival that peaked during the Engraftment phase (**Extended Data Fig.4b**), suggesting the start of an active response to tumor presence.^38,40^

Although CRC cells maintained a regenerative-like state (**Fig.4c**) during the Engraftment phase (days 1–2), they showed increased oxidative stress and reduced glycolysis signatures, which indicated active metabolic adaptation to the new environment (**Fig.4b**). Kupffer cells remained the dominant TME population (**Fig.4g**) but mounted a pro-inflammatory response as indicated by TNFα, IL-1β and IL-6 signaling pathway upregulation in tumor-proximal Kupffer cells (**Extended Data Fig.4c**, **Fig.4h**). This pro-inflammatory pulse was short-lived, since TNFα and IL-1β expression decreased within 24h-48 hours with the onset of the Expansion phase, but targeted a range of liver cell populations (**Extended Data Fig.4d**). It activated liver endothelial cells, as indicated by upregulation of *Cd74* and *Fn1* (**Extended Data Fig.4e**), which would in turn facilitate recruitment of different myeloid and lymphoid immune populations, such as neutrophils, macrophages, dendritic cells and T cells.^56–58^ Likewise, we observed beginning recruitment of mRegDCs (mature Regulatory DCs) and conventional DC1s with opposing effects on T cell activity: DC1-derived CXCL9 promotes CD8 T cell recruitment (CXCL9-CXCR3) and mRegDC-derived CCL22 promotes immunosuppressive Treg recruitment (CCL22-CCR4) (**Extended Data Fig.4f**).^55–57^ This CCL22 production was likely further enhanced by high PGE2 synthesis in tumor cells which was already initiated during survival and peaked during engraftment phase (**Extended Data Fig.4g**).^59^ Furthermore, mRegDCs expressed high levels of PD-L1, which highlighted their potential role in early protection of metastases against adaptive immunity (**Extended Data Fig.4e**). IL-6 signaling was likely responsible for stimulating high expression of *Saa1* and *Saa2* in tumor-proximal hepatocytes (**Extended Data Fig.4e**), which can lead to increased liver fibrosis.^60^ Beyond the release of pro-inflammatory signals, tumor-proximal Kupffer cells also produced higher levels of *Ccl9*, *Cxcl16* and *Cxcl2*, which likely facilitated recruitment of multiple additional cell populations namely monocytes (CCL9-CCR1), neutrophils (CXCL2-CXCR2) and T helper cells (CXCL16-CXCR6) (**Extended Data Fig.4f**). Indeed, we observed beginning infiltration of monocyte-derived macrophages (“Cxcl9+ Antigen presenting” clusters) and neutrophils in the TME during the engraftment phase (**Fig.4g**). Moreover, Kupffer cell-derived IL-1β likely induced expansion of IL-1R-expressing fibroblasts (**Fig.4g, Extended Data Fig.4h-i**) and concomitant TGFβ upregulation in tumor-proximal Kupffer cells (**Extended Data Fig. 4b**) further reinforced fibroblast activation and early fibrosis.^61–63^

During the Expansion phase (days 3–10), we observed the highest proliferative activity and changed metabolic signatures for both tumor and TME cells, particularly in the form of increased oxidative phosphorylation (**Fig.4b and Extended Data Fig.5a**). Tumor cells diversified from a predominantly regenerative state into proliferative and Lgr5-re-expressing states (RSL-Lgr5^+^ transition-proliferative” and “Lgr5^+^ PD-L1^+^ clusters, **Fig.3g**, **4c**), with “Lgr5^+^ PD-L1^+^” showing strong interferon-response (**Fig.3h**), that coincided with the highest presence of T cells in metastatic lesions (**Fig.4e**) and is likely responsible for the observed high expression of PD-L1 in CRC cells (**Fig.3g**). At the same time the TME underwent significant reorganization, as Kupffer cells declined sharply (**Fig.4d,g**), while T cells were highly enriched in peritumoral areas (**Fig.4e**), an observation explained by earlier secretion of T-cell chemokines by dendritic (CXCL9, CCL22) and Kupffer (CXCL16) cells during the engraftment phase (**Extended Data Fig.4f**). Fibroblasts further expanded in the TME (**Extended Data Fig.4i**) and predominantly acquired a myCAF-like state (**Extended Data Fig.5b**).^49,64^ These fibroblasts also began expressing CX3CL1 and CXCL14 (**Extended Data Fig.4f**), driving a massive influx of PD-L2^+^ and SPP1^+^ M2-like monocyte-derived macrophages (**Figs. 4f–g**).^27,35^ This transition marks a functional switch from Kupffer-cell-driven inflammation to a tumor-permissive, fibroblast- and macrophage-dominated microenvironment.

During the Hypoxia phase (days 15–30), we observed increased hypoxia-related signatures in tumor cells as indicated by expansion of “Lgr5^+^ hypoxic” tumor cluster that showed high activity of HIF1a signaling pathway (**Fig.4b-c**). This also coincided with a metabolic switch towards glycolysis, as tumor cells adapt to reduced oxygen availability (**Fig.4b**). We observed even higher enrichment of fibroblasts at metastatic lesions (**Fig.4g, Extended Data Fig.4i**) and further enrichment of monocyte-derived macrophages, which dominated the CRC metastatic microenvironment (**Fig.4f-g**). Monocyte-derived macrophages that expressed markers suggesting an M2-like phenotype (“PD-L1^+^ M2-like” and “SPP1^+^ M2-like” monocyte-derived macrophages) were the most enriched subtypes (**Fig.4g**) and together with activated fibroblasts formed a dense capsule around metastatic lesions (**Fig.4f-g, Extended Data Fig.4i**), accompanied by angiogenic endothelial expansion (**Fig.4g, i**), near-complete exclusion of Kupffer cells (**Fig.4d**) and T cells (**Fig.4e**) from the tumor core and accumulation of immunosuppressive markers in the TME (**Extended Data Fig.5c**). The resulting TME closely recapitulated the highly immunosuppressive microenvironment of pMMR/MSS CRC patients with liver metastases that combines T-cell exclusion, hypoxia, high TGFβ signaling and broad expression of checkpoint ligands.^65–67^

Overall, these data show that EnviroTag enabled detailed reconstruction of metastasis-TME co-development from the point of individual tumor cell arrival in the liver to overt macro-metastasis. We revealed dynamically changing communication networks of CRC liver metastases that suggest a central role of Kupffer cells in initiating a remodeling cascade in the metastatic microenvironment starting within hours after metastatic seeding. Kupffer cell activation upon tumor cell interaction preceded fibroblast induction, which in turn could be directly linked to monocyte recruitment and differentiation into immunosuppressive macrophages. Through these sequential events, the hepatic niche is reprogrammed from an early inflammatory state into a fibroblast- and macrophage-dominated, immunosuppressive ecosystem that facilitates metastatic growth and immune evasion (**Fig.4j**).

## Kupffer cells are the first responder cells upon CRC arrival at the liver and instruct CRC microenvironment maturation

Our temporally resolved analysis of CRC metastatic evolution revealed a surprisingly specific interaction of CRC cells with Kupffer cells, during early metastatic phases (**Extended Data Fig.6a**), which eventually led to Kupffer cell activation and initiation of a pro-inflammatory response (**Fig.4j**). This observation prompted us to further dissect their role in CRC liver metastasis. Previous studies had linked Kupffer cells both with anti-tumor roles ^37,68–72^ and pro-tumorigenic effects in established metastases^73,74^. Therefore, we wondered whether our time-resolved TME analysis could help to explain these opposing observations. Focusing on the early phases of metastasis we observed that Kupffer cells were the dominant source of TGFβ during the Survival and Engraftment phases, whereas monocyte-derived macrophages contributed strongly to later TGFβ production (**Extended Data Fig.7a**). Interestingly, CRC cells with mutations in the TGFβ pathway (pre-clinical models and patient data) have much higher metastatic potential^30,75^, which prompted us to investigate whether the initial Kupffer-cell TGFβ response is an effective barrier to metastatic progression. Indeed, TGFβ pathway status strongly influenced metastatic outcome, as CRC-Smad4^WT^ organoids (*p53^KO^;Apc^KO^;Kras^G12D^*) formed smaller, less proliferative metastases than CRC-Smad4^KO^ counterparts (*p53^KO^;Apc^KO^;Kras^G12D^Smad4^KO^*) at day 10, and their numbers dropped sharply by day 15 as TGFβ-producing monocyte-derived macrophages accumulated in the TME (**Extended Data Fig.6b-d, Extended Data Fig.7b**). Also, TGFBR2 knockout fully rescued both effects, confirming that growth restriction in CRC cells was TGFβ-dependent (**Extended Data Fig.7c**). To test whether these effects depended on Kupffer cells, we transiently depleted Kupffer cells during the Survival and Engraftment phases using a low-dose clodronate liposome regimen that depleted hepatic Kupffer cells (**Extended Data Fig.7d-f**) without affecting systemic monocyte populations (**Extended Data Fig.7g**).^76,77^ Kupffer cell depletion caused a 30-fold increase in metastatic foci from CRC-Smad4^WT^ cells, confirming that Kupffer-cell-derived TGFβ exerts potent anti-metastatic activity against TGFβ-signaling-competent tumor cells (**Extended Data Fig.6e-f**). A significant but smaller 4-fold increase was also observed for CRC-Smad4^KO^ cells (**Extended Data Fig.6e-f**), indicating additional TGFβ-independent anti-tumor functions. These findings provide a direct mechanistic link for the strong selective pressure favoring TGFβ pathway-inactivating mutations in metastatic CRC.

In addition to this anti-tumor role, our data predicted Kupffer cells to be the central node in initiation of TME maturation. Strikingly, transient Kupffer cell depletion during the Survival and Engraftment phases profoundly and irreversibly altered TME composition 15 days later, even in TGFβ-insensitive CRC-Smad4^KO^ metastases. Histological and flow cytometric analysis of clodronate-treated mice revealed near-complete failure of fibroblast activation, markedly reduced monocyte and neutrophil recruitment, and striking disruption of the characteristic stromal capsule surrounding established metastases (**Fig.5a-c, Supplementary Videos 2–3**). As a result, T cells were found in closer proximity to tumor cells, suggesting enhanced potential for tumor–immune contact in the absence of TME maturation (**Fig.5a-b**). VASA-seq of tumor cells from clodronate-treated mice (**Extended Data Fig.8a**) showed reduced fetal/regenerative and inflammatory signatures (**Fig.5d, Extended Data Fig.8b-c**), aligning with loss of Kupffer cell-derived inflammatory signals. Tumors also showed increased oxidative phosphorylation (**Fig.5d**) and a moderate increase in proliferation scores (**Extended Data Fig.8b**). Expression of *Cd274* was also reduced compared to control tumors (**Extended Data Fig.8c**), which together with decreased hypoxia (**Fig.5d, Extended Data Fig.8d**) and reduced macrophage recruitment (**Fig.5a-c**) suggest an overall loss of immunosuppressive signaling within these lesions. Consistently, control tumors were strongly enriched for the CMS4 transcriptional subtype associated with poor prognosis,^78^ whereas tumors from clodronate-treated mice showed CMS2-associated features (**Extended Data Fig.8e**). Likewise, CRC patients whose tumors expressed transcriptional programs resembling those of clodronate-treated metastases exhibited improved clinical outcomes compared to patients expressing control tumor signatures (**Extended Data Fig.8f**). Therefore, we could not only confirm the predicted central role of Kupffer cells in initiating the cascade of events that ultimately led to development of a highly immunosuppressive microenvironment, but unveiled a critical tumor-Kupffer cell interaction checkpoint early in metastasis that fundamentally changed the trajectory of metastatic development.

**Fig. 5:**
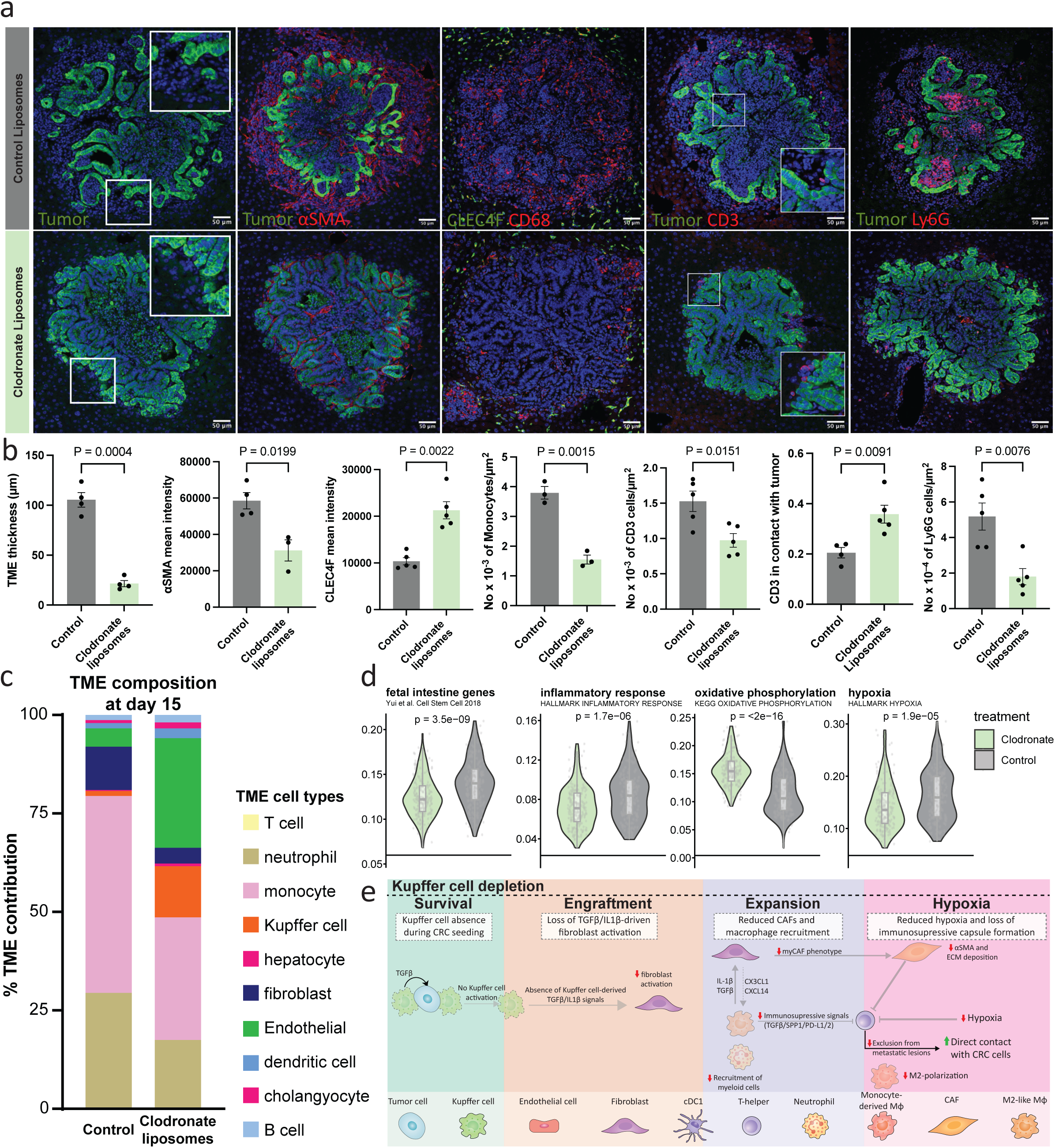
Transient Kupffer cell depletion during metastatic seeding irreversibly alters tumor and TME co-evolution. **a**, Representative immunofluorescence images of liver sections from mice pre-treated with control or clodronate liposomes and analyzed 15 days post-transplantation with CRC organoids, stained for activated fibroblasts (αSMA^+^), monocyte-derived macrophages (CLEC4F^-^CD68^+^), T cells (CD3^+^) and neutrophils (Ly6G^+^). **b**, Quantification of TME-enriched cell populations from a. Data represent mean ± s.e.m.; n = 3–4 mice per group; unpaired two-tailed t-test with Welch’s correction. **c**, Stacked bar chart of TME cell composition in CRC metastases from control and clodronate-treated mice, based on flow cytometry analysis at 15 days post-transplantation. **d**, Violin plots of selected transcriptional signatures in tumor cells index-sorted from control and clodronate-treated mice transplanted with EnviroTag-CRC organoids and profiled by VASA-seq at 15 days post-transplantation. **e**, Schematic of the altered tumor–TME communication network during metastatic progression in clodronate-treated mice.

Taken together, our data resolves previous contradictory reports on pro- and anti-tumorigenic roles of Kupffer cells in CRC liver metastasis. On the one hand, Kupffer cells are the first cells to engage newly arrived metastatic cells and have direct anti-tumor activity during metastatic seeding with particular potency against CRC cells with intact TGFβ signaling, due to their immediate TGFβ response. On the other hand, we uncovered the necessity of tumor-Kupffer interactions to initiate a cascade of events that directly promoted pro-tumorigenic TME maturation towards a high-resilience phenotype. Absence of this interaction during the first days of metastatic seeding changed the trajectory of metastatic development resulting in lesions that lacked fibroblast activation, immunosuppressive macrophage recruitment and development of hypoxia. These results highlight Kupffer cells as critical decision makers whose early engagement with disseminated tumor cells shapes both tumor-intrinsic transcriptional programs and the development of a pro-metastatic microenvironment.

## IL-1β signaling initiates CRC microenvironmental maturation cascade and its blockade resensitizes metastatic CRC to immune checkpoint inhibition

Having established that early tumor–Kupffer cell contact initiates pro-tumorigenic TME maturation, we asked whether specific targeting of downstream signals could block the resilience promoting role of Kupffer while maintaining their anti-tumorigenic functions. Among Kupffer-cell-derived mediators, IL-1β emerged as the leading candidate reasoning that it peaked earliest during the Survival and Engraftment phases (**Fig.6a**), directly signaled to IL-1R-expressing fibroblasts (**Fig.6b**), which in turn produced CX3CL1 and CXCL14 to attract monocyte-derived populations at metastatic sites (**Extended Data Fig.4f**), and prior studies link IL-1β to αSMA induction and myofibroblast activation in the liver.^61,79^ Transient pharmacological blockade of IL-1β, at either receptor or ligand level, during the Survival and Engraftment phases (**Extended Figure Data 9a**) phenocopied the TME effects of Kupffer cell depletion, resulting in markedly reduced activation of tumor-proximal fibroblasts, and significantly impaired neutrophil and macrophage recruitment to metastatic sites, preventing formation of the characteristic stromal capsule (**Fig.6c–d, Extended Data Fig.9b–c**). Critically, unlike Kupffer cell depletion, IL-1β blockade did not increase metastatic burden (**Fig.6d**), demonstrating that transient IL-1β inhibition selectively disrupted immunosuppressive TME maturation while leaving intact the early anti-metastatic functions of Kupffer cells. IL-1β therefore represents a key molecular switch through which a single early Kupffer cell–tumor cell interaction commits the metastatic microenvironment to an immunosuppressive trajectory.

**Fig. 6:**
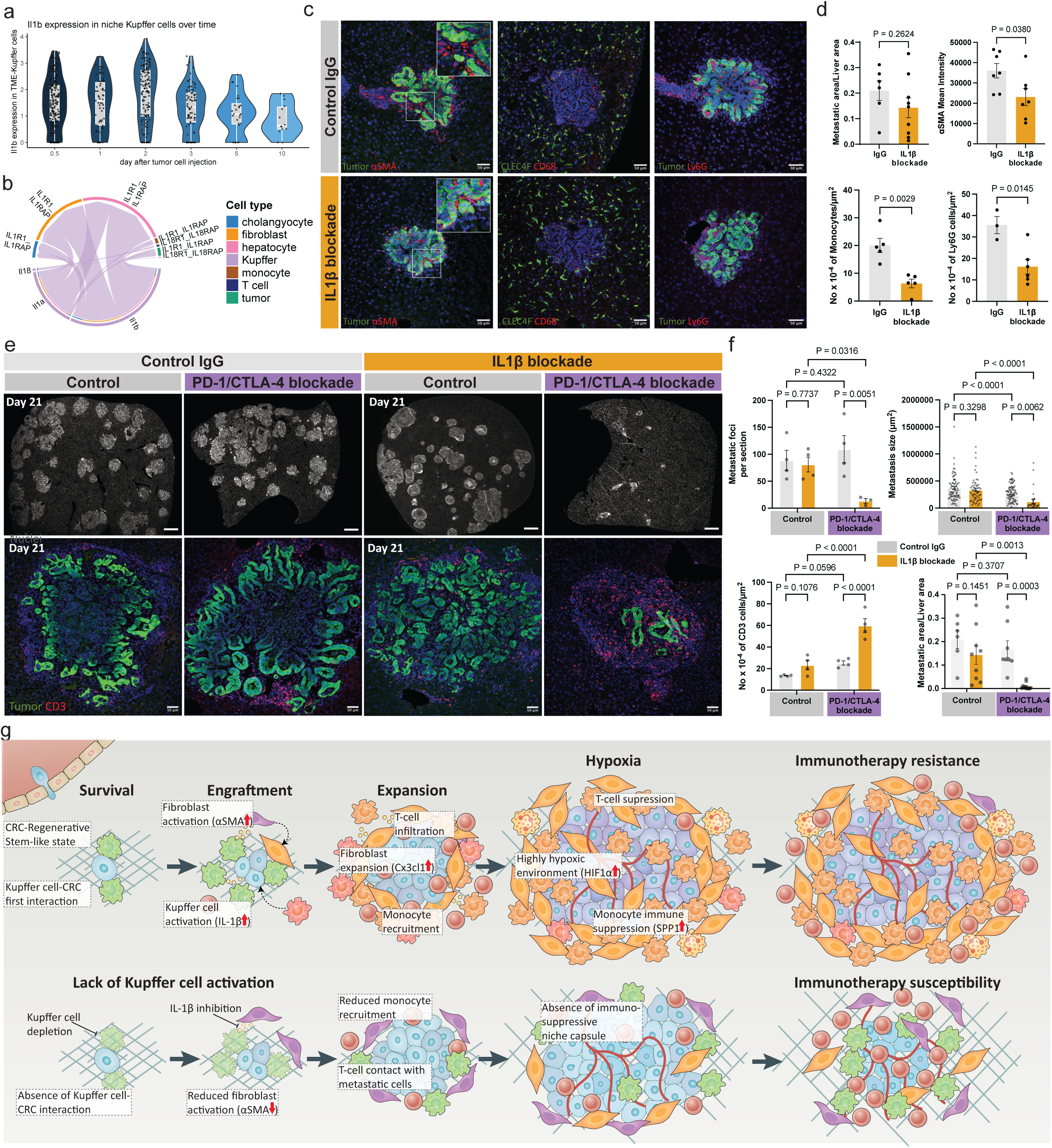
IL-1β signaling initiates CRC microenvironmental maturation cascade and its blockade resensitizes metastatic CRC to immune checkpoint inhibition. **a**, Violin plots of Il1b expression in tumor-proximal Kupffer cells across metastatic phases. **b**, CellChat2 ligand–receptor interaction analysis showing the IL-1β signaling network between TME cell populations. **c**, Representative immunofluorescence images of liver sections from control or IL-1β-blockade-treated mice at 10 days post EnviroTag-CRC transplantation, stained for activated fibroblasts (αSMA^+^), monocyte-derived macrophages (CLEC4F^-^CD68^+^), T cells (CD3^+^) and neutrophils (Ly6G^+^). **d**, Quantification of TME-enriched cell populations from c. Data represent mean ± s.e.m.; n = 3 mice per group; unpaired two-tailed t-test with Welch’s correction. **e**, Representative liver section images from control or anti-PD-1/CTLA-4-treated mice at 21 days post-transplantation with EnviroTag-CRC organoids, with or without prior transient IL-1β blockade (see Extended Data Fig. 9d). **f**, Quantification of metastatic burden and CD3^+^ T cell presence in the TME from mice in e. Data represent mean ± s.e.m.; n = 4 mice per group; two-way ANOVA. **g**, Schematic of CRC–TME co-evolution from the moment of metastatic seeding to macro-metastasis formation, in the presence or absence of Kupffer-cell-derived signals.

Previous studies have shown that CRC patients with pMMR/MSS profile show very poor responses to immune checkpoint inhibitors due to development of anti-inflammatory TMEs.^5,6,66,78,80^ Our metastatic CRC model genetically represented this pMMR/MSS subtype^81^, and indeed led to development of highly immunosuppressive environments in advanced metastases (**Extended Data Fig.5c**), that could be prevented by Kupffer cell depletion or temporary IL-1β inhibition. We therefore tested whether transient IL-1β blockade during early engraftment could render established metastases susceptible to later checkpoint inhibition. Mice received IL-1β blockade from day 0.5 to day 2, then anti-PD-1/CTLA-4 treatment once macro-metastatic lesions had developed on day 15 (**Extended Data Fig.9d**). As expected, checkpoint inhibition alone produced no significant reduction in metastatic number or size in control animals, with T cells excluded from tumor cores and confined to peripheral regions (**Fig.6e–f**). In striking contrast, prior IL-1β blockade profoundly sensitized metastases to checkpoint inhibition, resulting in near-complete clearance of CRC metastatic lesions and an overall reduction in metastatic burden by 93.7% (**Fig.6e–f**). T cells were the dominant population in the reorganized TME, found in direct contact with tumor cells (**Fig.6e–f**). These data demonstrated that transient IL-1β blockade prevented the development of immunosuppression in the metastatic TME and rendered these otherwise resistant metastases susceptible to immunomodulatory therapy. This underscores the potential of targeting early metastatic events to steer tumor–microenvironment co-evolution toward states that remain vulnerable to treatment and lack core mechanisms of cancer resilience (**Fig.6g**).

## Discussion

Over recent years it has become increasingly clear that successful metastatic engraftment depends on the complex interplay of tumor cells and their microenvironment. EnviroTag addresses a fundamental limitation of existing proximity-labelling technologies, the inability to capture niche interactions of individual cells in primary tissue and exploits this capability to reconstruct the full developmental trajectory of CRC-microenvironment co-evolution during liver metastasis. Our findings identified Kupffer cells as the very first cell type to engage CRC cells and revealed a dual and opposing role for these liver-resident macrophages as anti-metastatic guardians that restrict TGFβ-sensitive tumor cell engraftment and as essential nucleation points for immunosuppressive TME maturation through IL-1β-driven fibroblast activation and monocyte recruitment. The selective pressure favoring TGFβ pathway-inactivating mutations in metastatic is a direct consequence of the first function,^30,75^ while the near-universal failure of immune checkpoint inhibition in pMMR/MSS CRC is a direct consequence of the second.^5,6,78^

By identifying IL-1β as the molecular root of this cascade, we show that these two functions can be disentangled. A temporary IL-1β blockade during early engraftment was sufficient to permanently redirect TME co-evolution, preventing fibroblast activation, macrophage capsule formation and hypoxia, and rendering otherwise refractory pMMR/MSS metastases sensitive to immune checkpoint inhibition. Given that IL-1β inhibitors including anakinra, canakinumab and rilonacept are already in routine clinical use for autoinflammatory diseases, these findings raise the question of whether prophylactic IL-1β inhibition in pMMR/MSS CRC patients at high metastatic risk could prime later immunotherapy responses. The EnviroTag dataset additionally revealed temporally distinct alternative intervention points, including Kupffer-cell-derived TNFα, tumor-derived PGE_2_ and fibroblast-derived CX3CL1 and CXCL14, which could probably disrupt the TME maturation cascade and prevent immunosuppression. Further studies will be needed to explore the role and the therapeutic potential of manipulating these signals in developing and already established metastases.

The concept of tissue-resident macrophages acting as initiators of TME maturation cascades appears to extend beyond the liver. Alveolar macrophages regulate dormancy and niche formation in pulmonary metastasis,^82,83^ microglia are among the earliest responders to brain metastases with strong IL-1β and TNF production,^84^ and peritoneal-resident macrophages support CRC peritoneal seeding through immunosuppressive cytokine secretion.^85^ Together with our findings, these studies suggest that early macrophage–tumor cell interactions may represent a conserved and broadly exploitable checkpoint in metastatic progression across organs. EnviroTag and similar spatially resolved technologies will be key to further dissect such early and transient macrophage–tumor interactions.

Beyond metastasis, the universal design of EnviroTag based on an engineered receptor–ligand system with single-cell sensitivity, makes it broadly applicable for probing rare cellular niches of any type. Moreover, this sensitivity would enable coupling of ligand production with reporter systems to facilitate precise mapping of the relationships between cellular states and the microenvironments that shape them. Ultimately, a deeper understanding of the dynamic interactions between cells and their niches will lay the foundation to manipulate cell fate, regenerative responses or even disease progression.

## Resource Availability

Further information and requests for resources and reagents should be directed to and will be fulfilled by the lead contact, Helmuth Gehart.

Available organoids can be requested by contacting the lead author, and will be provided upon reasonable request subject to institutional guidelines.

## Data and code availability

- Single-cell RNA-seq data have been deposited at GEO: GSE314137 and are publicly available as of the date of publication. For reviewing purposes private access token will be generated and distributed.

## Acknowledgements

We thank Prof. Manfred Kopf for kindly providing CMV-Cre mouse line. We are grateful to all members of the ETH Flow Cytometry Core Facility for assistance with cell sorting. We thank all members of EPIC for animal welfare and husbandry. We thank all the members of the ETH Scientific Center for Optical and Electron Microscopy (ScopeM), for their assistance in this work. We thank Single Cell Discoveries for their help with project design, single-cell sequencing services, and data analysis. This project had received funding from the European Research Council (ERC) under the European Union’s Horizon 2020 research and innovation program grant agreement No. 949781.

## Author contributions

V.B. and H.G. designed the study and wrote the paper, with input from all other authors. V.B. performed experiments and analyzed the data. H.G. analyzed the data, performed bioinformatics analysis of VASA-sequencing data, acquired funding and supervised the overall execution of the study. L.A. generated CRC mutant organoids, provided assistance in mouse experiments and analyzed data. N.K. performed quantification of imaging data. F.M. provided flow cytometry expertise and designed antibody panel for liver flow-cytometry analysis. N.R. provided assistance in organoid genetic engineering.

## Supplementary information

**Supplementary Video 1**: EnviroTag-mediated microenvironment labelling at the micro-metastatic stage (DAPI Tumor EnviroTag CD31). Related to Fig. 2.

**Supplementary Video 2**: Loss of fibroblast activation near metastatic lesions in the absence of Kupffer cells (Left panel: Control, Right panel: Clodronate treated, DAPI Tumor αSMA). Related to Fig.5.

**Supplementary Video 3**: Failure of macrophage recruitment in the TME upon Kupffer cell depletion. (Left panel: Control, Right panel: Clodronate treated, DAPI Tumor CD68) Related to Fig.5.

---

**Extended Data Fig. 1:**
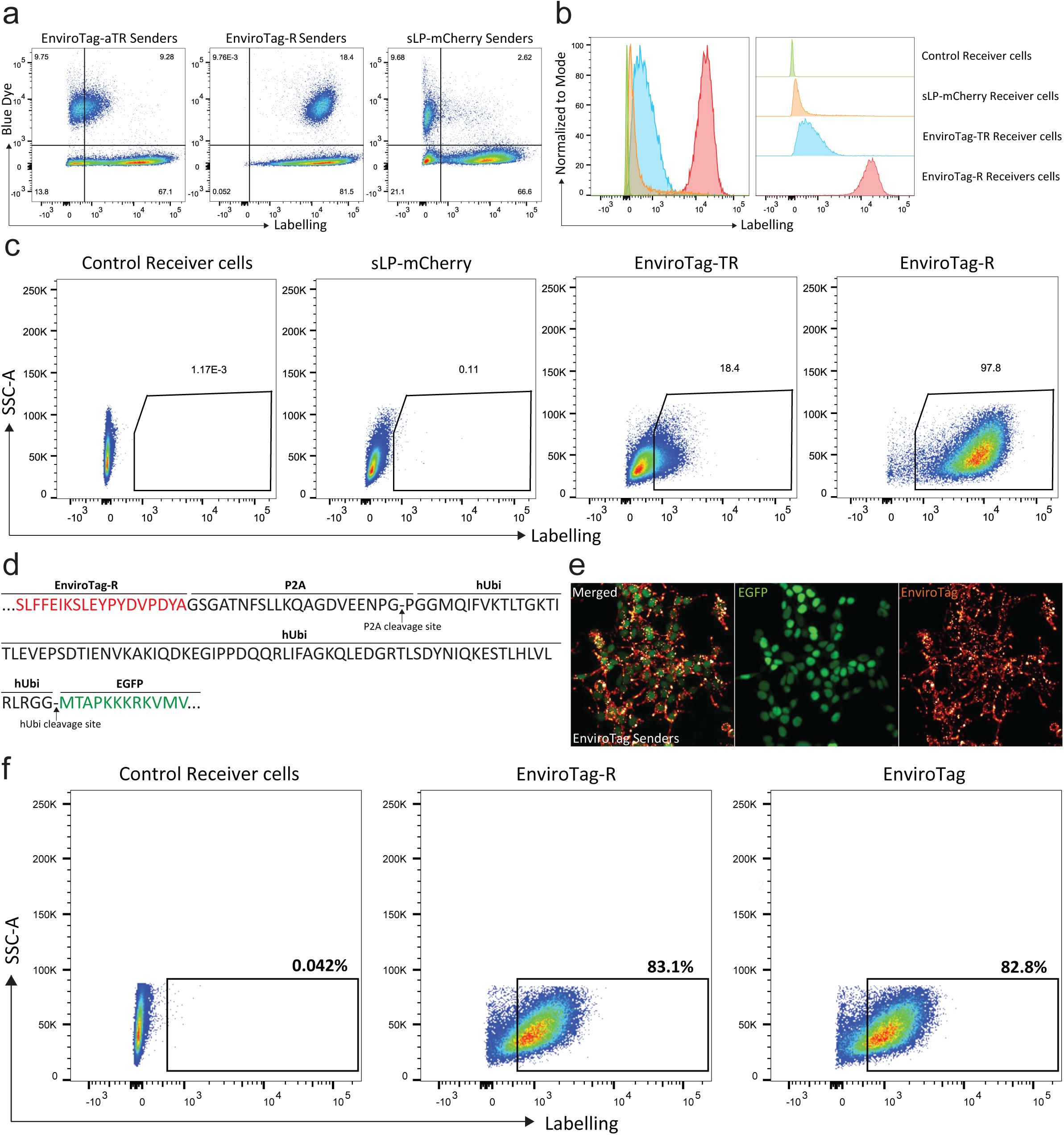
EnviroTag optimization and comparison to passive-uptake labelling system. Related to Fig.1. **a**, Flow cytometry of receiver cells stained with a blue fluorescent dye and co-cultured with EnviroTag-aTR, EnviroTag-R or sLP–mCherry sender cells at a 4:1 ratio, analyzed after 48 h **b**, Quantification of fluorescence intensity of labelled receiver cells from **a**. **c**, Flow cytometry of DTR-expressing HEK293T receiver cells treated with 20% conditioned medium from EnviroTag-aTR, EnviroTag-R or sLP–mCherry sender cells for 24 h. Data are representative of three independent experiments. **d**, Amino acid sequence of the EnviroTag construct encoding EnviroTag-R and EGFP separated by P2A and human ubiquitin (hUbi) linkers; arrows indicate predicted P2A and hUbi cleavage sites. **e**, Confocal microscopy of HEK293T-EnviroTag sender cells showing correct subcellular localization of EnviroTag-R (cytoplasm/secreted) and EGFP (nuclear) fluorophores. **f**, Flow cytometry of HEK293T receiver cells treated with 20% conditioned medium from EnviroTag-R or full-length EnviroTag sender cells for 24 h, demonstrating receptor-dependent label transfer.

**Extended Data Fig. 2:**
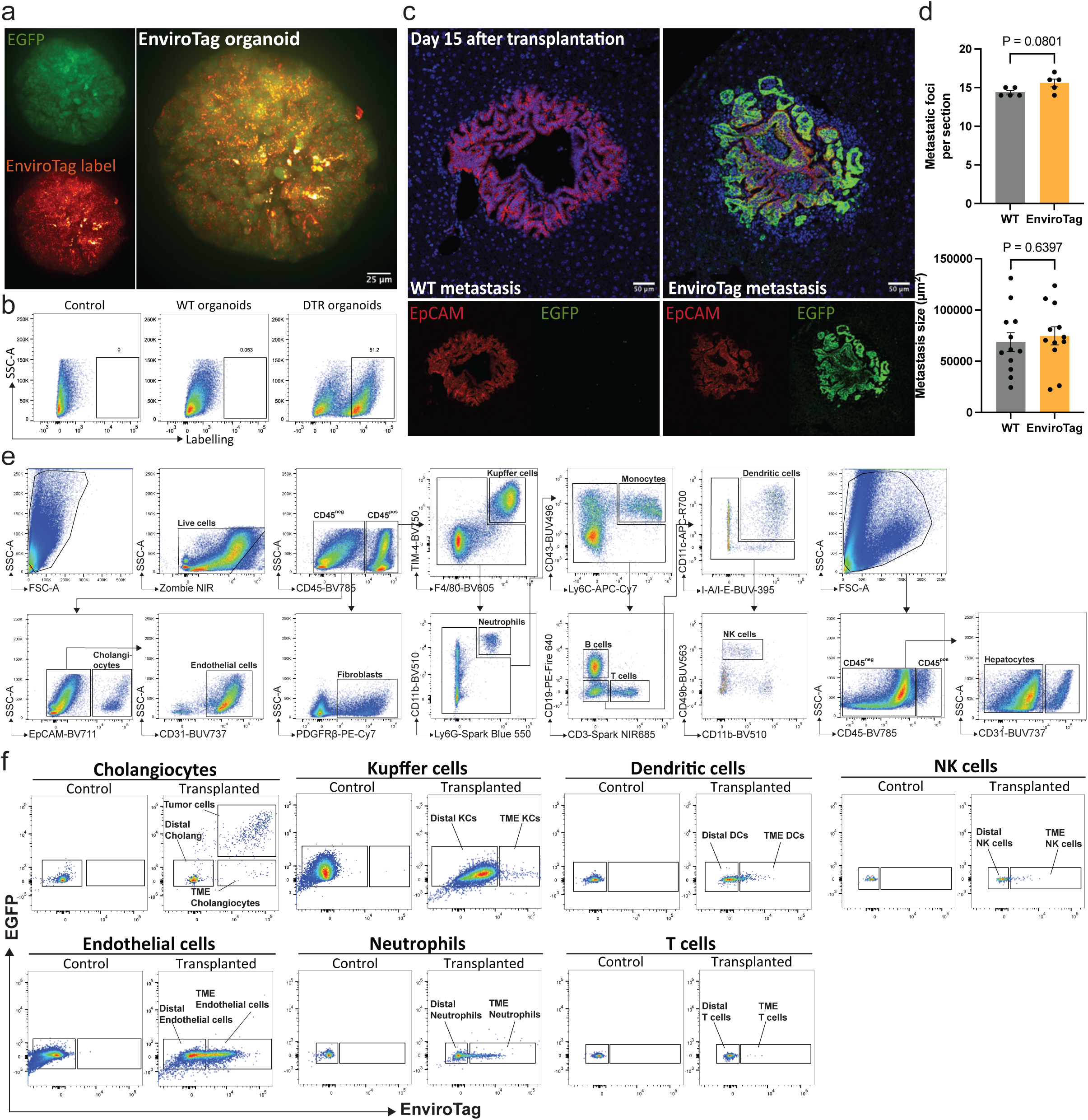
EnviroTag-CRC organoids show similar metastatic efficiency to WT-CRC ones and enable robust labelling of tumor-proximal cells in vivo. Related to Fig.2. **a**, Confocal microscopy of CRISPR–Cas9-engineered EnviroTag-CRC organoids. **b**, Flow cytometry of wild-type (WT) and DTR-expressing mouse colon organoids treated with conditioned medium from EnviroTag-CRC organoids for 24 h. Data are representative of three independent experiments. **c**, Confocal imaging of liver sections from mice co-injected with EnviroTag-CRC and non-fluorescent CRC organoids at a 1:1 ratio, analyzed 15 days post-transplantation. **d**, Quantification of total tumor area from c, demonstrating equivalent metastatic efficiency of EnviroTag-expressing and control CRC organoids. Data represent mean ± s.e.m.; n = 3 mice. **e**, Gating strategy for flow cytometry analysis of hepatic immune and non-immune cell populations. **f**, Flow cytometry quantifying EnviroTag labelling efficiency across distinct hepatic cell populations in dissociated livers from EnviroTag-CRC-transplanted mice at 10 days post-transplantation.

**Extended Data Fig. 3:**
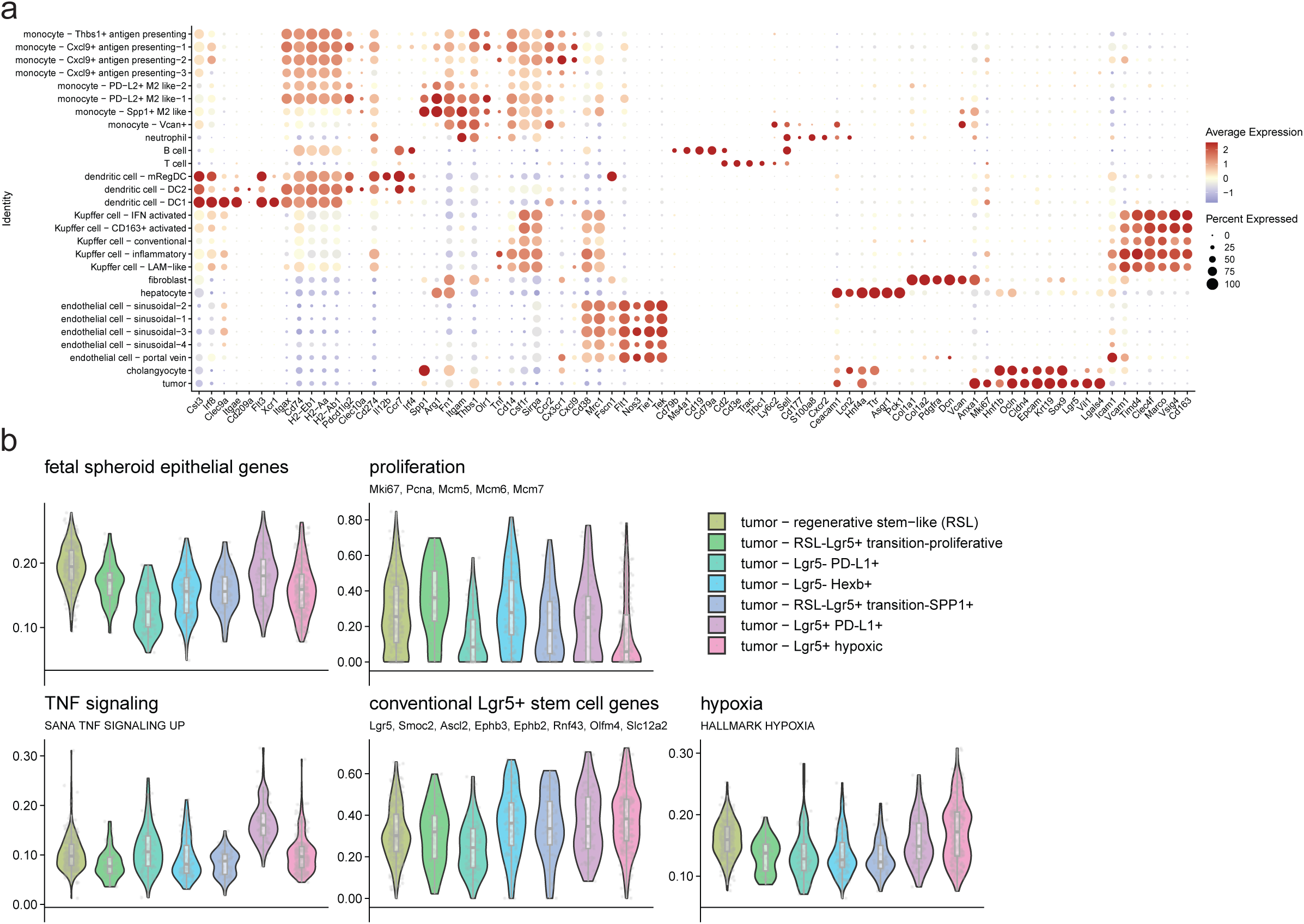
Molecular features of tumor and microenvironment cell clusters identified by EnviroTag in combinations with VASA-seq. Related to Fig.3. **a**, Dot plots indicating differential expression of genes between different subclusters of Fig.3b. **b**, Violin plots of selected signatures expressed between tumor subclusters of Fig.3e.

**Extended Data Fig. 4:**
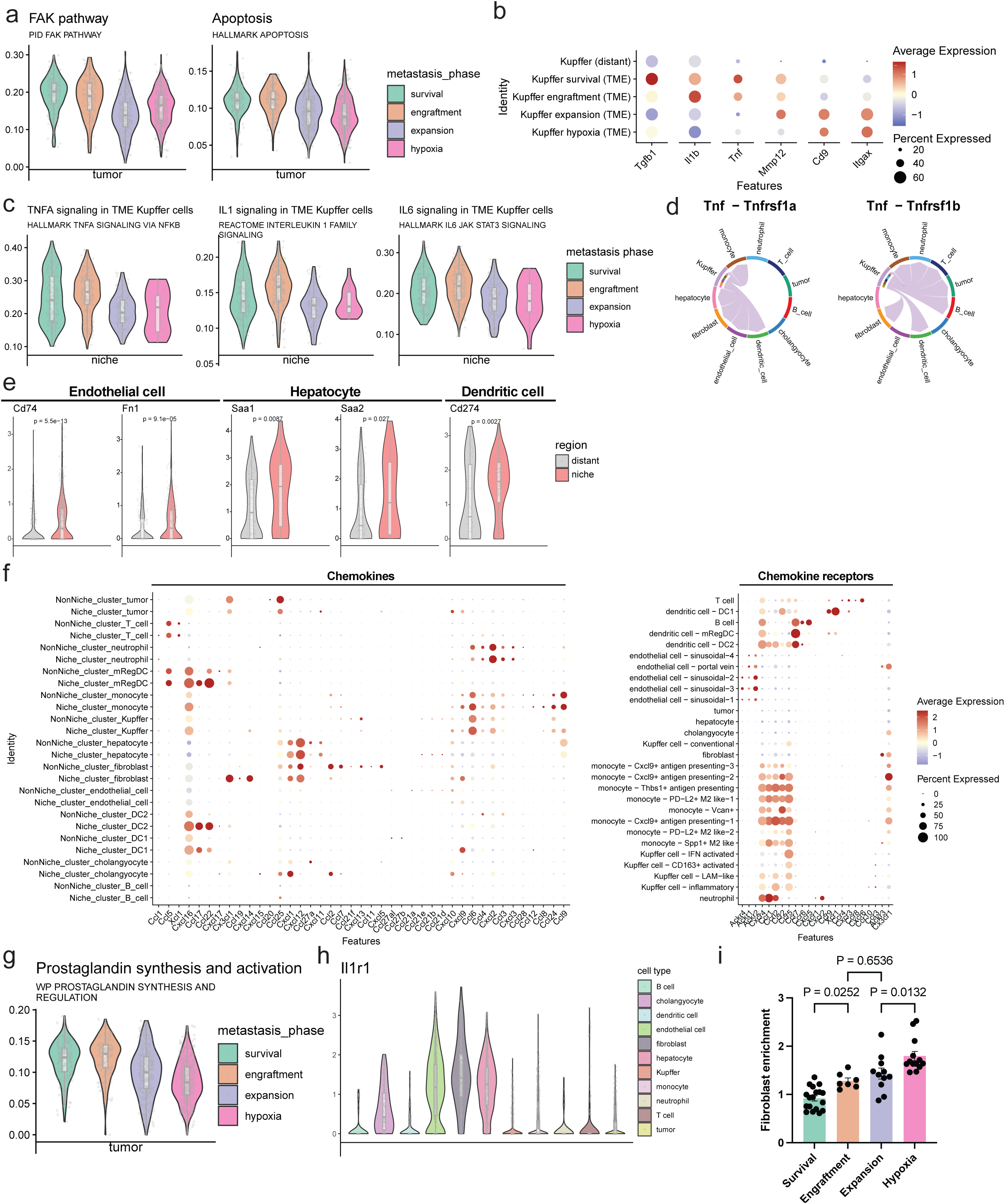
Dynamic changes in tumor cells and their microenvironment during metastatic progression. Related to Fig.4. **a**, Violin plots of selected transcriptional signatures in tumor cells across Survival, Engraftment, Expansion and Hypoxia phases. **b**, Dot plot of selected gene expression in tumor-proximal and distant Kupffer cells. **c**, Violin plots of selected transcriptional signatures in tumor-proximal Kupffer cells across metastatic phases. **d**, CellChat2 ligand–receptor interaction analysis showing the TNFα signaling network. **e**, Violin plots of differentially expressed genes between tumor-proximal and distant endothelial cells, hepatocytes and dendritic cells. **f**, Dot plot of chemokine and cognate receptor expression across cell populations in the dataset. **g**, Violin plots of prostaglandin synthesis signature expression in tumor cells across metastatic phases. **h**, Violin plots of *Il1r1* expression across cell populations in the dataset. **i**, Quantification of fibroblast enrichment (Desmin^+^ cells) in the TME during metastatic progression. Data represent mean ± s.e.m.; n=6–8 mice per group; one-way ANOVA.

**Extended Data Fig. 5:**
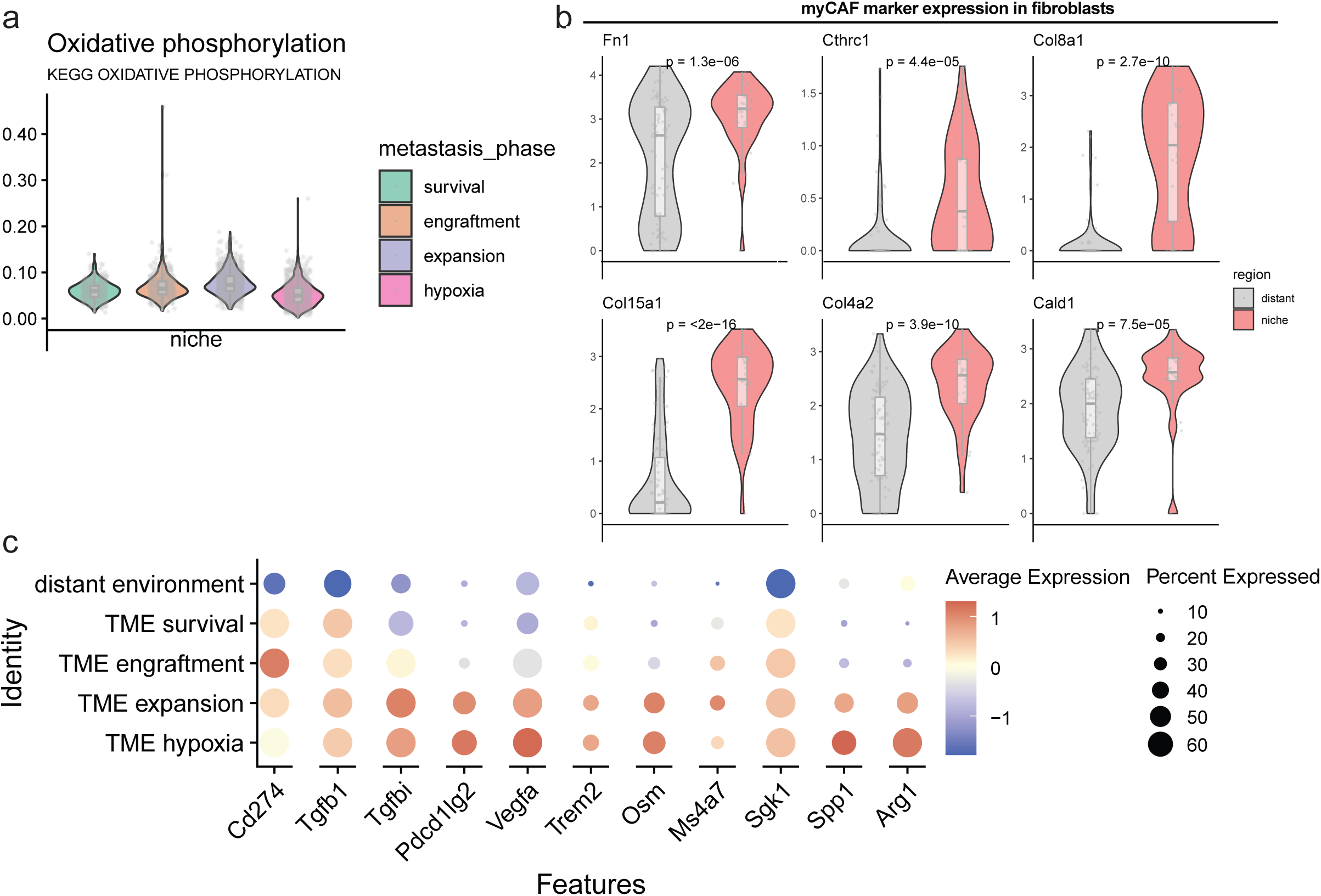
Increased metabolic reprogramming and immunosuppression during late metastatic phases. Related to Fig.4. **a**, Violin plots of oxidative phosphorylation signature expression in TME cells across Survival, Engraftment, Expansion and Hypoxia phases. **b**, Violin plots of differentially expressed myCAF marker genes between tumor-proximal and distant fibroblasts. **c**, Dot plot of immunosuppressive molecule expression in tumor-proximal and distant cell populations.

**Extended Data Fig. 6:**
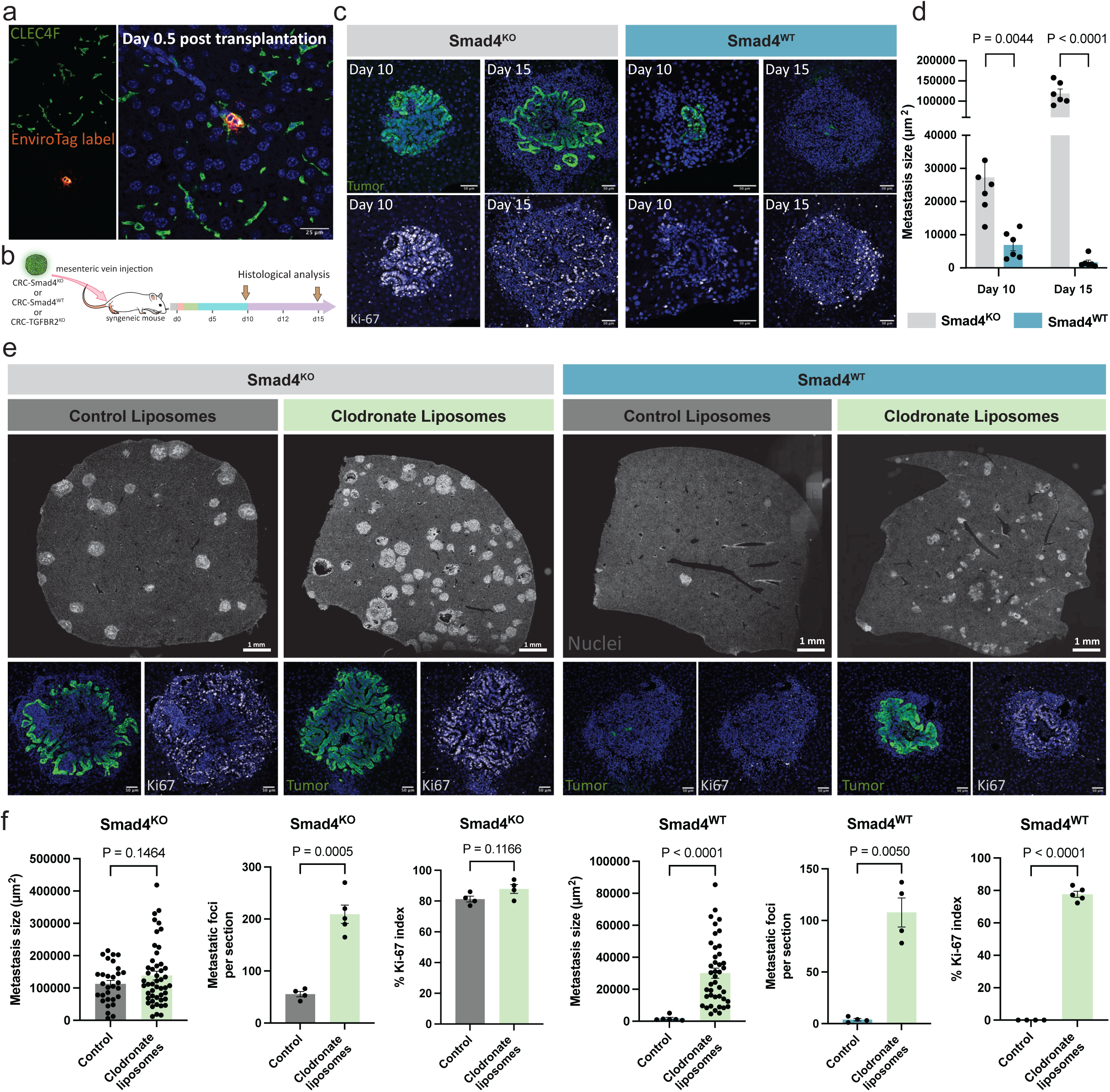
Kupffer cell derived TGFβ limits metastatic efficiency of CRC with intact pathway components. Related to Fig.5. **a**, Confocal image of EnviroTag-labelled Kupffer cells (CLEC4F^+^) 12 hours after EnviroTag-CRC organoid transplantation. **b**, Schematic of the experimental strategy for assessing metastatic efficiency of CRC organoids with wild-type or mutant TGFβ pathway components. **c**, Representative liver section images at 10 and 15 days post-transplantation with CRC-*Smad4^KO^* or CRC-*Smad4^WT^* organoids, stained with indicated antibodies. **d**, Quantification of metastatic tumor size from **c**. Data represent mean ± s.e.m.; n = 3 mice per group; unpaired two-tailed t-test with Welch’s correction. **e**, Representative liver section images from mice pre-treated with control or clodronate liposomes, sacrificed 15 days post-transplantation with CRC-*Smad4^KO^* or CRC-*Smad4^WT^* organoids. **f**, Quantification of metastatic burden and Ki-67 index from **e**. Data represent mean ± s.e.m.; n = 3–4 mice per group; unpaired two-tailed t-test with Welch’s correction.

**Extended Data Fig. 7:**
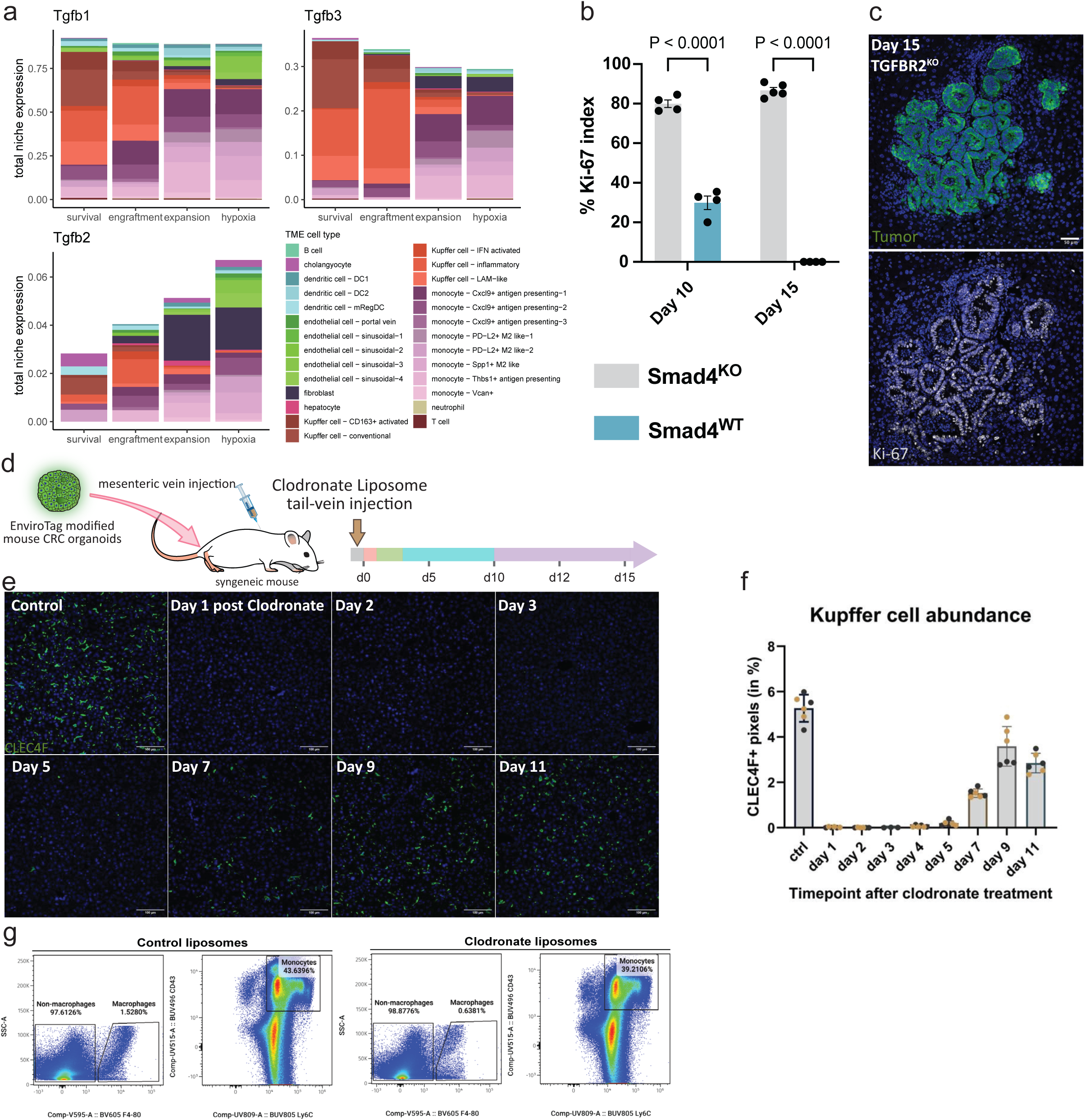
TGFβ levels in the liver during metastatic progression and Kupffer cell depletion strategy. Related to Fig.5. **a**, Stacked bar charts quantifying the relative contribution of TME cell populations to total TGFβ production across metastatic phases, based on VASA-seq data. **b**, Quantification of tumor Ki-67 index from Extended Data Fig. 6c. Data represent mean ± s.e.m.; n = 3 mice per group; unpaired two-tailed t-test with Welch’s correction. **c**, Representative liver section images at 15 days post-transplantation with CRC-*Tgfbr2^KO^* organoids. **d**, Schematic of the experimental strategy for transient Kupffer cell depletion *in vivo*. **e**, Confocal imaging of liver sections stained for CLEC4F at indicated timepoints after clodronate liposome administration, demonstrating depletion kinetics. **f**, Quantification of CLEC4F^+^ pixel area from **e**. liposomes. **g**, Flow cytometry quantification of splenic macrophages and monocytes from mice treated with control or clodronate liposomes, confirming specificity of hepatic Kupffer cell depletion.

**Extended Data Fig. 8:**
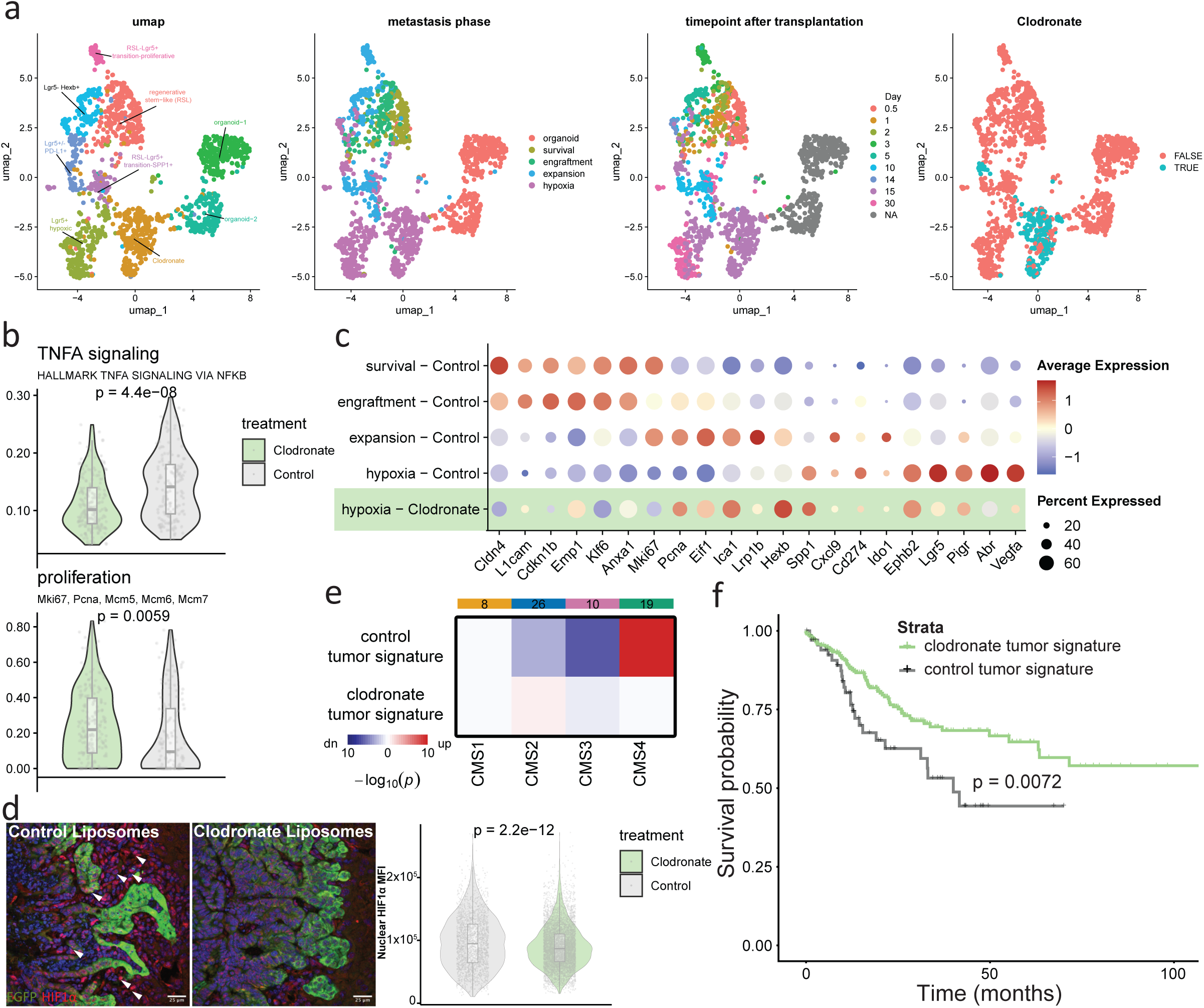
CRC metastases developed in the absence of Kupffer cells lack immunosuppressive features and show favorable prognosis signatures. Related to Fig.5. **a**, UMAPs of tumor cells from control and clodronate-treated mice. **b**, Violin plots of selected transcriptional signatures in index-sorted tumor cells from control and clodronate-treated mice transplanted with EnviroTag-CRC organoids, profiled by VASA-seq at 15 days post-transplantation. **c**, Dot plot of differentially expressed genes in tumor cells from control and clodronate-treated mice across metastatic phases. **d**, Confocal imaging and quantification of HIF1α in CRC metastatic lesions at 15 days post-transplantation from control and clodronate-treated mice. **e**, Heatmap of CMS1-4 transcriptional subtype signature expression in tumor cells from control and clodronate-treated mice. **f**, Kaplan–Meier survival analysis of CRC patients stratified by enrichment for control or clodronate-associated tumor transcriptional signatures.

**Extended Data Fig.9:**
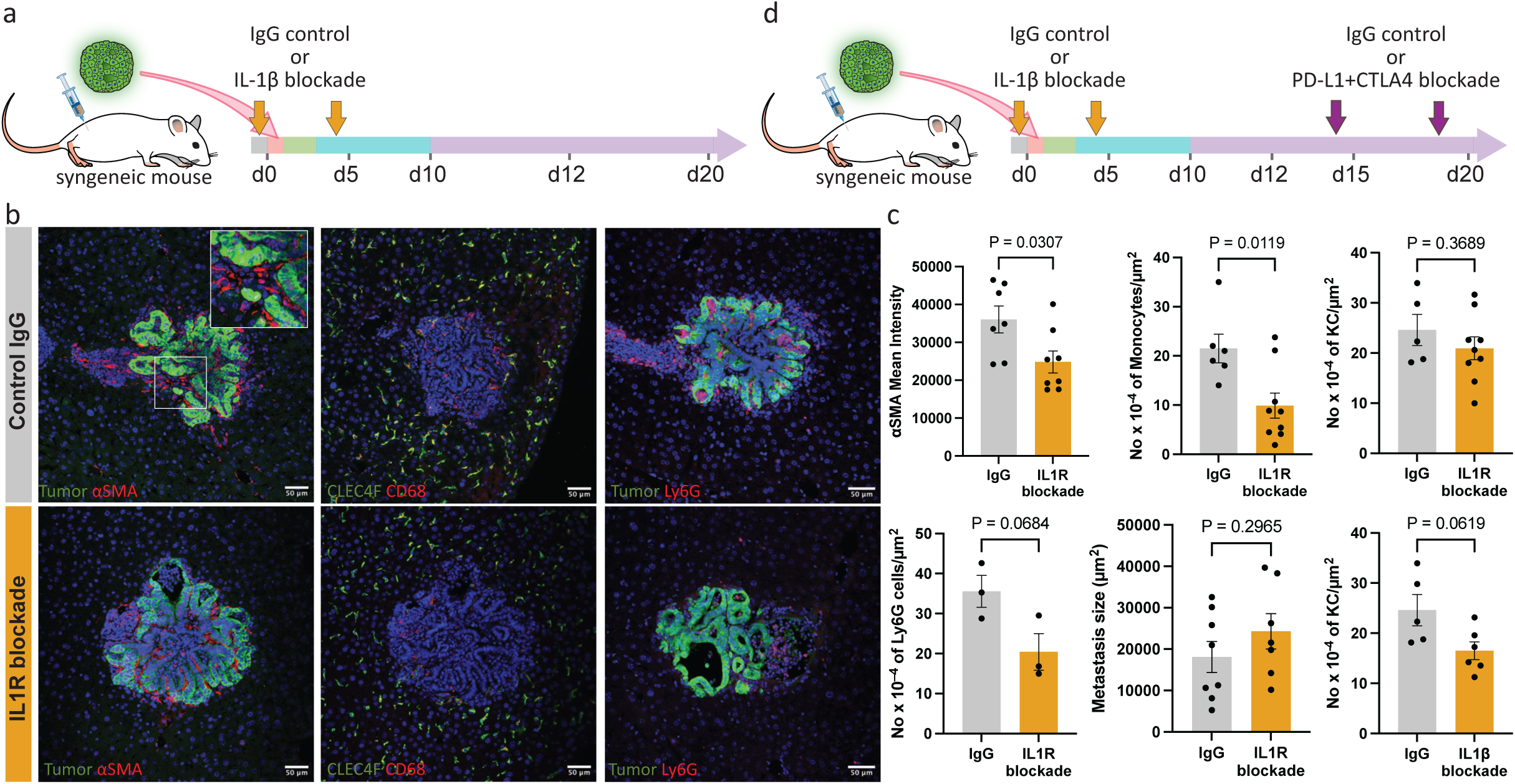
Transient IL-1β inhibition prevents TME maturation similarly to Kupffer cell depletion. Related to Fig.6. **a**, Schematic of the experimental strategy for transient IL-1β signaling inhibition *in vivo*. **b**, Confocal imaging of liver sections from control or IL-1R-blockade-treated mice stained with indicated antibodies at 10 days post EnviroTag-CRC transplantation. **c**, Quantification of TME-enriched cell populations from **b**. Data represent mean ± s.e.m.; n = 3 mice per group; unpaired two-tailed t-test with Welch’s correction. **d**, Schematic of the experimental strategy for combined transient IL-1β inhibition and immune checkpoint inhibition *in vivo*.

## Methods

### Mice

Rosa26-CreERT2 (#008463) and Rosa26-iDTR (#007900) mouse lines were purchased from Jackson laboratories, and they were bred to generate Rosa26-CreERT2;Rosa26-iDTR hemizygous mice. CMV-Cre mice were donated by Professor Manfred Kopf and were bred with Rosa-iDTR mice to generate CMV-Cre;Rosa26-iDTR mice. For transplantation experiments Rosa26-CreERT2;Rosa26-iDTR and CMV-Cre;Rosa26-iDTR mice were used. All mice were in the B6J background and maintained under a 12 h–12 h light–dark schedule. They were bred and housed in community cages in accordance with the Swiss Animal Protection Ordinance. At the experimental end point, mice were euthanized by raising the CO2 concentrations. All the experimental procedures were performed in accordance with Swiss Federal regulations and approved by the Cantonal Veterinary Office as described in animal experimentation license ZH174-2022.

### Generation of HEK293T-EnviroTag sender cells and co-culture with receiver cells

To generate HEK293T-EnviroTag sender cells and receiver cells, HEK293Ts were transfected with 2 ug of EnviroTag reporter sender or receiver construct and 0.5 ug of a piggyBac-containing plasmid using Lipofectamin 2000 (Thermo Fisher Scientific) in 6-well plates according to manufacturer’s instruction. Reporter cells were selected with 5 ug/mL Blasticidin (Thermo Fisher Scientific). For co-culturing senders with receivers, cells were dissociated using TrypLE (Gibco), counted and co-cultured at desired cell ratio. Co-culures were analyzed 48 hours later by flow cytometry using BD LSRFortessa.

### Preparation of conditioned-media and labelling efficiency test

EnviroTag-HEK293T sender cells were plated in 10cm plates and were allowed to reach approximately 80% confluency. Then their medium was changed with 10 mL DMEM-10%FBS which was conditioned for 48 hours. After 48 hours, the medium was collected and spun at 300g for 10 min. Next, the supernatant was collected and spun at 2,000g for 10 min. This supernatant was collected and used as conditioned medium. For assessing labelling efficiency in receiver cells, the conditioned medium was diluted in receiver-cell growth medium at a final concentration of 20%. Receiver cells were analyzed by flow cytometry at various indicated timepoints using BD LSRFortessa.

For EnviroTag organoid-derived conditioned medium, multiple 50 uL droplets were plated in 6 well plates (approximately 6-8 per well) and once fully grown organoids were formed their medium was replaced with fresh growth medium that was conditioned for 48 hours. Subsequently, the conditioned medium was collected and processed as described above.

### Mouse primary hepatocyte isolation and co-culture with EnviroTag colon organoids

To isolate mouse primary hepatocytes, CMV-Cre;Rosa26-iDTR mice were euthanized by CO2. Subsequently, the vena cava was cannulated and the liver was perfused with prewarmed HBSS (without Ca^2+^, Mg^2+^) (Thermo Scientific) containing 25 mM HEPES and 0.5 mM EDTA to chelate calcium and wash out blood. After liver was clear from blood, it was perfused with prewarmed digestion buffer that consists of HBSS (with Ca^2+^, Mg^2^) (Thermo Scientific), 25 mM HEPES (Thermo Fisher Scientific) and 25 ug/mL Liberase TM (Roche Diagnostics). After digestion, the liver was dissected out gently and was transferred to a 10-cm dish containing HBSS. The liver sack was ruptured with fine tip forceps and cells were released using a cell lifter. Cell suspension was filtered through 70 um strainer and washed twice with HBSS. Hepatocytes were pelleted and enriched by centrifugation at 50 g. Next, hepatocytes were resuspended in 10 mL low-glucose DMEM (Gibco) containing 5% FBS and 1x PenStrep (Thermo Fisher Scientific). Hepatocyte suspension was mixed with 10 mL Percoll (Sigma-Aldrich) solution (90% Percoll in 1x PBS) and was centrifuged at 200 g for 10 min at 4°C. The pellet was washed and centrifuged twice at 50 g to remove residual non-hepatocyte liver cells. Then hepatocytes were counted and plated in 6 wells (approximately 500.000 hepatocytes per cell) in low-glucose DMEM containing 5% FBS and 1x PenStrep for 3 hours. After 3 hours medium was replaced with Williams E medium (Gibco) containing 1x GlutaMax (Thermo Fisher Scientific) and 1x PenStrep (Thermo Fisher Scientific). For the co-culture, dissociated EnviroTag mouse colon organoids were seeded on top of the hepatocyte layer (approximately 500 cells per 6 well). Co-cultures were analyzed after 48 hours using a Leica SP8 confocal microscope.

### Vector construction for organoid mutagenesis

The sgRNAs for CRISPR/Cas9-mediated genome editing were designed using the CRISPOR online tool (http://crispor.tefor.net) according to published guidelines.^86^ Complementary oligonucleotides corresponding to the target sequences (e.g., mApc_gRNA_F and mApc_gRNA_R) were synthesized, annealed, and phosphorylated using T4 Polynucleotide Kinase (NEB) following the manufacturer’s instructions. Annealed sgRNA oligos were ligated into the BbsI (Thermo Fisher Scientific)-digested pSpCas9(BB) vector (Addgene plasmid #48139) using T7 DNA ligase (NEB). The ligation mixtures were transformed into E. coli Stellar competent cells (Takara Bio) by heat shock, and colonies were selected on LB agar containing 100 µg/mL ampicillin. Correct sgRNA insertion was verified by colony PCR and confirmed by Sanger sequencing using a U6 promoter primer. Verified sgRNA-Cas9 constructs were purified using a plasmid midiprep kit (Macherey-Nagel) and stored at –20°C until use.

### Mouse colon organoid isolation, culture and genetic engineering

Mouse colons were harvested from C57Bl6/J mice (The Jackson Laboratory), cleaned and flushed with PBS (without Ca^2+^, Mg^2+^) (Thermo Fisher Scientific). Then the colon was cut open and scraped off with a glass slide and cut into small pieces using scalpels. After repeated washes, the crypt fraction was incubated with 5 mM EDTA (Sigma-Aldrich) in PBS (without Ca^2+^, Mg^2+^) (Thermo Fisher Scientific) for 45 min to separate crypts from the muscle layer. Subsequently, crypts were mechanically detached, strained, washed and pelleted. Crypts were resuspended in cold BME (Cultrex, Biotechne) and plates at approximately 150 crypts/50 uL BME droplets. After droplets solidified at 37°C for 10-20 min, growth medium was added.

Growth medium of wild-type mouse colon organoids consists of Advanced DMEM/F12 (Gibco) supplemented with 1x PenStrep (Thermo Fisher Scientific), 1x GlutaMax (Thermo Fisher Scientific), 10 mM Hepes (Thermo Fisher Scientific), 50 ng/mL EGF (PeproTech), 1% Wnt-3a conditioned medium (made in-house), 2.5% R-spondin-1 conditioned medium (made in-house), 1% Noggin conditioned medium (made in-house), 1x B27 (Thermo Fisher Scientific) and 1.25 mM n-Acetylcysteine (Sigma-Aldrich). Growth medium of CRC-PASK (*p53^KO^;Apc^KO^;Smad4^KO^;Kras^G12D^*) mutant organoids consists of Advanced DMEM/F12 (Gibco) supplemented with 1x PenStrep (Thermo Fisher Scientific), 1x GlutaMax (Thermo Fisher Scientific), 10 mM Hepes (Thermo Fisher Scientific), 1x B27 (Thermo Fisher Scientific) and 1.25 mM n-Acetylcysteine (Sigma-Aldrich). Growth medium of CRC-PATK (*p53^KO^;Apc^KO^;Tgfbr2^KO^;Kras^G12D^*) and CRC-PAK (*p53^KO^;Apc^KO^;Kras^G12D^*) mutant organoids consists of Advanced DMEM/F12 (Gibco) supplemented with 1x PenStrep (Thermo Fisher Scientific), 1x GlutaMax (Thermo Fisher Scientific), 10 mM Hepes (Thermo Fisher Scientific), 1% Noggin (made in-house) 1x B27 (Thermo Fisher Scientific) and 1.25 mM n-Acetylcysteine (Sigma-Aldrich). Organoids were maintained at 37°C and 5% CO2, medium was changed every 2-3 days and they were split by mechanical dissociation at 1:4 ratio when needed. To generate EnviroTag-colon organoids and CRC mutant organoids, colon organoids were dissociated into single cells using TrypLE (Gibco). Cells were transfected with the 800 ng of EnviroTag reporter construct and 200 ng of a piggyBac-containing plasmid or with 1000 ng of plasmids containing sgRNAs for mouse *p53*, *Apc*, *Smad4* or *Tgfbr2* genes, using Lipofectamine 2000 (Thermo Fisher Scientific) according to manufacturer’s instructions. The transfection mixtures were added to single-cell suspensions in growth medium supplemented with 10 uM Rocki (Tocris) in 96-wells (approximately 50.000 cells/well). The plate and spun down at 400 g for 1 hour at 30°C and then incubated for 4 hours at 37°C with 5% CO_2_ before being collected and plated in BME (Biotechne). EnviroTag organoids were selected with 5 ug/uL Blasticidin (Thermo Fisher Scientific). For mutant p53 selection, organoids were cultured in the presence of 10 µM Nutlin-3 (R&D Systems). For mutant Apc organoids were cultured in the absence of Wnt-3a and R-spondin-3. For mutant Smad4 or Tgfbr2 selection, organoids were cultured in the presence of 10 ng/ml TGF-β (PeproTech).

To generate *Kras^G12D^* mutant organoids, colon organoids were dissociated into single cells using TrypLE (Gibco). Single cells were filtered through a 70 µm strainer. 250.000 cells per reaction were used for electroporation. Electroporation buffer (SE Cell Line Nucleofector Solution with Supplement 1) and RNP complex (100 pM recombinant Cas9 with 120 pmol KRAS sgRNA and 100 pmol repair oligo were prepared). Cells were resuspended in 20 µL electroporation buffer. After 5 µL of the RNP complex was added to single cells, they were transferred to a cuvette (SE Cell Line 4D-Nucleofector TM X Kit S) and electroporated using the SE cell line ER-100 program in the 4D-Nucleofector® X Unit. After electroporation cells were washed and plated in BME. For mutant KrasG12D, organoids were cultured in the absence of EGF and presence of 1 uM Gefitinib (Selleck Chemicals).

To confirm mutagenesis, organoid genomic DNA was extracted using Purelink™ Genomic DNA Mini Kit (Invitrogen) according to manufaturer’s instruction. Genomic regions of Kras, Apc, Tp53, Smad4 and Tgfbr2 were PCR amplified using genotyping primers (e.g. mApc_geno_F and mApc_geno_R) and sequenced using sequencing primers (e.g. mApc_seq_F) to confirm successful genetic engineering.

### Mouse CRC organoid transplantation though mesenteric vein injection

CRC organoids were dissociated into single-cells using TrypLE (Gibco) and resuspended in appropriate volume of Advanced DMEM/F12 (Gibco) containing 10 uM Rocki (Tocris). Mice received a pre-emptive dose of meloxicam (5mg/kg) 30-60 minutes before surgery. Mice were initiatlly sedated using an induction box delivering 5% Isoflurane/O2 and after anesthesia confirmation they were transfered to a nose cone for anesthesia maintenance (1.5-2.5% isoflurane and 0.4-0.6% O2). The area to be insised was firstly disinfected using 2% Chlorhexidine solution. An intestinal loop is exposed via an abdominal incision (ca. 2cm). Then cells were injected in the mesenteric vein using a 27G needle (approx 100.000 cells in 100 uL solution), the intestine was repositioned, and the wound was closed via a discontinuous resorbable suture. After surgery the animals were kept at 37°C until they were moving on all four limbs.

### Tissue fixation and histology

For liver fixation mice were euthanized, the vena cava was cannulated, and the liver was perfused with prewarmed PBS to remove blood and subsequently with either 4% PFA or 10% Formalin. Subsequently the liver was dissected out and was immersed in 4% PFA (Sigma-Aldrich) or 10% Formalin (Sigma) for 16-24 hours at 4°C.

Formalin-fixed livers were dehydrated subsequently embedded in paraffin. Finally, the embedded samples were sectioned with a microtome, and immunostainings were performed on 5 um sections. For staining, tissues were deparaffinized, rehydrated before antigen retrieval was performed in citrate buffer for 30 minutes. After antigen retrieval, tissues were permeabilized with PBS-0.1% Triton X-100, blocked in PBS-0.1% Triton X-100 (Sigma-Aldrich) containing 2% BSA (Blocking buffer) and incubated overnight with primary antibodies at 4°C. The primary antibodies used are the following: anti-GFP (1:1000, Abcam, Cat# ab6673), anti-mCherry (1:500, Abcam, Cat# ab167453). anti-CD3 (1:150, Abcam, Cat# ab16669), anti-EpCAM (1:500, Thermo Fisher Scientific, Cat# MA5-29698), anti-CD68 (1:500, Abcam, Cat# ab125212), anti-CLEC4F/CLECSF13 (1:200, R and D Systems, Cat# AF2784), anti-Desmin (1:200, Abcam, Cat# ab15200), anti-Ly6G (1:500, Abcam, Cat# ab238132), anti-CD4 (1:500, Abcam, Cat# ab288724), anti-CD8 (1:200, Cell Signaling Technology, Cat# 98941), anti-FOXP3 (1:200, Abcam, Cat# ab253297).

PFA-fixed lobes were washed with PBS and kept in 30% sucrose overnight and subsequently frozen in Tissue Freezing Medium (Leica). Frozen livers were cut on a cryotome, and immunostainings were performed on 16 um sections. Alternatively, PFA-fixed livers were embedded in 2% low-melting agarose (Sigma-Aldrich) and 60 um sections were obtained using a vibratome. For staining, tissues were washed with PBS, permeabilized with PBS-0.1% Triton X-100, blocked in PBS-0.1% Triton X-100 containing 2% BSA (Blocking buffer) and incubated overnight with primary antibodies at 4°C. The primary antibodies used are the following: anti-CD31 (1:200, BD Biosciences, Cat# 612802), anti-alpha smooth muscle Actin [SP171] (1:200, Abcam, Cat# ab150301), anti-CD68 (1:500, Abcam, Cat# ab125212).

After primary antibody incubations, tissues were washed and incubated with fluorescently-labelled secondary antibodies (Thermo Fisher Scientific) for 2 hours at room temperature. Nuclei were counterstained with DAPI (Thermo Fisher). Slides were mounted with Prolong Glass Antifade Mountant (Invitrogen) and imaged using a Leica SP8 confocal microscope.

### Flow cytometry analysis and sorting for VASA-seq

For flow cytometry analysis of mouse primary material, mice were euthanized, the vena cava was cannulated, and the liver was perfused with prewarmed HBSS (without Ca^2+^, Mg^2+^) (Thermo Fisher Scientific) containing 25 mM HEPES (Thermo Fisher Scientific) and 0.5 mM EDTA (Sigma-Aldrich) to chelate calcium and wash out blood. After liver was clear from blood, it was perfused with prewarmed digestion buffer that consists of HBSS (with Ca^2+^, Mg^2^), 25 mM HEPES and 25 ug/mL Liberase (Roche Diagnostics). Subsequently, the liver was dissected out and minced using scalpels and digested with a GentleMACS dissociator (Miltenyi Biotec) in RPMI 1640 (Gibco) containing GentleMACS mouse tumor dissociation enzymes (Miltenyi Biotec). After 1 hour, digestion was halted with cold PBS-2%FBS. The suspension was filtered through a 70-μm nylon cell strainer and centrifuged at 300g for 10 minutes twice. Cells were resuspended in PBS-2%FBS and stained with antibodies for 30 minutes on ice. After antibody staining cells were washed twice and were analyzed using BD FACSymphony A5 SE.

To sort primary cells obtained from livers of transplanted mice cells were prepared as above, stained and re-filtered through a 70-μm nylon cell strainer directly before sorting. Sytox Red (Thermo Fisher Scientific) viability dye was added to the cells just before sorting. The sorting was performed using a BD FACSAriaIII and cells were sorted in VASA-seq capture plates (Single Cell Discoveries). Each well of a cell-capture plate contained a small 25 nL droplet of barcoded primers and 10 µL of mineral oil (Sigma M8410). After sorting plates were centrifuged, snap-frozen on dry ice and kept on -80°C until further analysis. Plates were shipped on dry ice to Single Cell Discoveries, where single-cell RNA sequencing was performed according to an adapted version of the VASA-seq protocol.^32^ Cells were enzymatically lysed, followed by fragmentation, end repair, poly(A)-tailing, reverse transcription, and second-strand synthesis. After second-strand synthesis, all the barcoded material from one plate was pooled into one library and amplified using in vitro transcription. Further, ribosomal aRNA was depleted. After depletion, adapter ligation, reverse transcription, and indexing PCR were performed to prepare a cDNA library. The cDNA library was paired-end sequenced on an Illumina Nextseq™ 500, high output, with a 1×75 bp Illumina kit (read 1: 26 cycles, index read: 6 cycles, read 2: 60 cycles).

### Mouse treatments

For transient Kupffer cell depletion mice were injected with Control or Clodronate liposomes (5 mg/kg, Liposoma) 48 hours before transplantation. For temporary IL-1β blockade, mice were injected with 50 ug of anti-IL-1β (Bio X Cell) or control IgG (Bio X Cell) 24 hours before and 3 days post transplantation. For temporary IL-1R blockade, mice were injected with 200 ug of anti-IL-1β (Bio X Cell) or control IgG (Bio X Cell) 24 hours before and 3 days post transplantation. For immune checkpoint inhibition, mice were injected with 200 ug anti-PD-1 (Leinco Technologies) and 200 ug anti-CTLA-4 (Leinco Technologies) or control IgG (Leinco Technologies) 14- and 19-days post transplantation.

### VASA-sequencing analysis

After mapping reads to the mouse genome, VASA-seq data were filtered using the following per-cell quality criteria: minimum unique molecular identifiers (UMIs) of 3,000, minimum detected genes of 1,500, maximum mitochondrial read content of 15%, and maximum ERCC spike-in read content of 15%.

Additional cells were excluded if they were recorded as double sorts into wells or exhibited a high doublet likelihood, based on flow cytometry data or co-expression of mutually exclusive cell type-specific markers. A cluster of low-quality cells characterized by high histone read content was also removed. The remaining 5,246 cells were analyzed using Seurat v5 ^87^ with normalization via sctransform ^88^ and integrated across sequencing batches using Harmony^89^.

Unsupervised clustering was performed using the Louvain algorithm, and clusters were annotated based on key marker expression (Figure 3B). For visualization in the overview figure (Figure 3A), clusters corresponding to the same cell type were merged. Tumor cells were re-clustered and analyzed separately without additional integration.

Flow cytometry data for individual cells were extracted from FACSAria III index files using a custom script and merged with single-cell metadata based on well identifiers. Fluorescence cutoffs for niche versus distant distinctions were determined for each cell population by automated detection of a distribution minimum between the maxima of the most and least intensely labeled cells.

To compare overall microenvironmental changes across metastatic phases, niche cells were pseudobulked per animal, and differential gene expression between phases was assessed using DESeq2 including batch effects in the model design.^90^

Ligand–receptor interaction analysis was performed using CellChat2^50^ with normalized expression matrices (normalized via Seurat v5, either complete or stratified by metastasis phase, restricted to tumor and TME cells) and cell type annotations. Enriched interactions were calculated with a minimum of five cells per population, disregarding population size.

Gene set enrichment analysis was conducted using the fgsea package ^91^ with gene signatures from MSigDB (H, C2, and C6 subsets). Literature-derived custom signatures were used where indicated in the text and figures. Gene set scoring on single cell data employed Mann-Whitney U statistic and was performed using the UCell package.

Progression free survival analysis was performed using the survival package^92^, while applying the cutpoint method of the survminer package for patient grouping (https://CRAN.R-project.org/package=survminer). Survival information and gene expression data were derived from the 2018 TCGA Pan Cancer Atlas via the cBioPortalData package (coadread_tcga_pan_can_atlas_2018_rna_seq_v2_mrna_median_all_sample_Zscores).

CMS identification was done using CMScaller 0.99.2.^93^.

All bioinformatic analyses were performed in R version 4.4.0 (R Foundation, https://www.r-project.org).

### Quantification of cell types enriched in EnviroTag-labelled metastatic niches

Regions of interest (ROIs) were manually defined in tumor and non-tumor regions. In tumor regions ROIs were defined based on EnviroTag-labeled areas. Image analysis was performed using FIJI (ImageJ, NIH). For each image, tumor-associated ROIs included only the EnviroTag-labelled area (exlluding tumor cells), while adjacent non-tumor ROIs were selected from morphologically normal tissue areas within the same field. Within each ROI, mean fluorescence intensity was quantified using the “Multi Measure” function in FIJI ROI Manager after background subtraction. Alternatively, cell number per unit area (cells/um²) was quantified using the “Cell counter” function. At least 3 images per condition were analyzed. Quantitative data were compiled in GraphPad Prism for statistical analysis. Statistical significance was determined using unpaired t test with Welch’s correction or one-way ANOVA as indicated in the figure legends. Data are presented as mean ± SEM unless otherwise stated. Differences were considered statistically significant at p < 0.05.

### Quantification HIF1a localization in liver metastases

Measurement of Hif1a signal from the nucleus was performed on tumor sections obtained from both control and clodronate liposome treated mice. Regions of interest (ROIs) for each section was extracted from creating a mask for the nuclei from DAPI channel using Cellpose. The mean fluorescence intensity for the Hif1a signal and the Tumor area (GFP labelled) was measured for each of the ROIs and the resulting table of measurement was analyzed using R studio. The ROIs that are devoid of Tumor area (or GFP labelling) were excluded from each sample by setting a global cut-off value (12500). Quantification was performed from a minimum of 3 images per sample, and the statistical significance was determined using unpaired t test. Data are presented as mean ± SEM unless otherwise stated. Differences were considered statistically significant at p < 0.05.

### Quantification of metastatic burden

Whole liver sections were imaged and analyzed using Olyvia (Olympus). For each section, the total tumor area was manually delineated based on EGFP fluorescence, and the total area of the liver section was measured. The metastatic burden was calculated as the total tumor area divided by the total liver section area. Quantification was performed on at least 2 non-consecutive sections (which were more than 200 um apart) per mouse and at least 3 biological replicates per condition. Statistical significance was determined using unpaired t test with Welch’s correction or one-way ANOVA as indicated in the figure legends. Data are presented as mean ± SEM unless otherwise stated. Differences were considered statistically significant at p < 0.05.

## Notes

### Competing Interest Statement

The authors have declared no competing interest.

